# Molecularly defined preoptic ensembles encode a behavior-gated parenting sequence

**DOI:** 10.64898/2026.12.10.773130

**Authors:** Mohammed Mostafizur Rahman, Didar Ciftci, Jacob Zavatone-Veth, Mustafa Talay, Amav Khambete, Lynne Xie, Rongxin Fang, Aaron R Halpern, Venkatesh Murthy, Xiaowei Zhuang, Catherine Dulac

**Author notes:** equal contribution (Mohammed Mostafizur Rahman, Didar Ciftci).

## Abstract

Infant caring requires coordination between specific motor activity and lasting motivational states. Molecularly defined hypothalamic neurons have been associated with the control of parenting, yet how a neuron’s molecular identity relates to its activity dynamics during caregiving is unknown, due to the difficulty in combining molecular and activity measurements. Here we developed Molecular Identity with Dynamic Activity Signals (MIDAS), a method that records both activity and molecular identity of deep-brain neurons. Activity imaging in freely behaving mice shows that caregiving is encoded by a sparse population resolving into four neuronal ensembles activated in a fixed sequence; first contact with infants, pup retrieval, pup grooming, and activity suppression. These ensembles form a sequence initiated by pup cues and gated step-by-step by the caregiving actions themselves, with most ensembles predominantly enriched in specific transcriptional cell types revealed by MIDAS. Parenting thus emerges as a robust, molecularly defined, sensory and behavior-gated neural sequence.

## INTRODUCTION

Parenting in mammals involves a profound reorganization of an animal’s priorities, physiology, and motivational state (Numan 2020; Kaplan et al. 2025; Hrdy 1999). Infant caregiving includes appetitive motor actions such as pup searching, retrieval, grooming, and nest-building, together with consummatory steps such as nursing and crouching, as well as suppression of competing responses such as infant-directed aggression or neglect. These behaviors are sustained by long lasting motivational drives and match the physiological and metabolic demands of caregiving (Numan and Insel 2003; Kohl and Dulac 2018; Kohl et al. 2018; Bridges 2015; Cao et al. 2025). In mice, parental behavior depends strongly on internal states such as sex, reproduction and experience. After giving birth, females become reliable caregivers that robustly retrieve, groom, nurse, and protect pups. Males switch from ignoring or attacking pups to caring for them upon becoming fathers, while virgin females show enhanced caregiving with repeated pup exposure (Rosenblatt 1967; Liu et al. 2013; Marlin et al. 2015; Carcea et al. 2021; Georgescu et al. 2022; Wu et al. 2014; Wilson et al. 2024). Thus, parenting is governed by the activity of neural circuits that are dynamically modulated by internal state, hormonal signals, experience and species-specific genetic information (Bailey and Isogai 2022; Mei et al. 2026; Miyamichi 2024; O’Neill and Lin 2025; Kohl and Dulac 2018; Wei et al. 2021; Stagkourakis et al. 2020).

The medial preoptic area (MPOA) of the hypothalamus is a central hub for parenting control: MPOA lesions abolish pup retrieval, nest-building, and other components of caregiving but sparing nursing (Fisher 1956; Numan 1974; Numan and Callahan 1980; Jacobson et al. 1980; Numan and Insel 2003). MPOA cell populations involved in parenting identified using immediate-early (IEG) mapping and genetic approaches have been shown to regulate distinct aspects of care, including infanticide suppression, pup retrieval, and parental motivation. Some cell types are active in all parenting animals, while others are recruited only in mothers (Sheng and Greenberg 1990; Kuroda et al. 2011; Matsushita et al. 2015; Lonstein et al. 2000; Calamandrei and Keverne 1994; Tsuneoka et al. 2015; Wu et al. 2014; Fang et al 2018; Moffitt et al. 2018; Logeman et al. 2025; Alcantara et al. 2025; Wei et al. 2018; Yoshihara et al. 2021). The MPOA is also a major target of hormones that promote maternal behavior. Accordingly, parenting-relevant cell populations express high levels of hormone receptors and various neuropeptides. These may allow the MPOA to coordinate physiological state with circuit activity and suggest that MPOA populations likely influence each other through slow neuromodulation (Numan et al. 1977; Krasnegor and Bridges 1990; Pedersen et al. 1982; Brown et al. 2017; Bridges 2015; Moffitt et al. 2018, Ammari et al. 2023; Stagkourakis et al. 2020;) as also observed in other systems (De La Cruz Rothenfusser et al. 2026).

It remains unknown how MPOA circuits combine sensory information with internal physiological state to select the appropriate caregiving action at a given moment. Moreover, whether molecularly defined cell types control specific behavioral components is still an open question. It has been shown that social behaviors, such as aggression, mating, and defense, involve slowly varying hypothalamic states that gate how sensory input drives behavior (Lin et al. 2011; Remedios et al. 2017; Karigo et al. 2021; Anderson 2016; Kennedy et al. 2020). Similarly, during parenting, brief pup-derived signals are interpreted through a persistent parental state (Kaplan et al. 2025; Kohl and Dulac 2018). Understanding how MPOA neural activity coordinates parenting steps requires linking moment by moment neural activity to the 70 transcriptionally distinct cell types identified in the MPOA (Moffitt et al. 2018). IEG mapping has been used extensively as a molecular readout of neuronal activity during behavior, but this approach only provides a time-averaged snapshot while missing the order, specificity, and duration of activity. In addition, not all active neurons express IEGs (Wan et al. 1992). Combining *in vivo* calcium imaging with *ex vivo* spatial transcriptomics can link sub-second activity to gene expression profile in the same neurons (Xu et al. 2020; Bugeon et al. 2022; Condylis et al. 2022; Yong et al. 2026; Prankerd, Shinn et al. 2026; Wang et al. 2026). However, such approaches remain rare, because registering individual neurons across modalities that differ in depth, resolution, and field-of-view size is difficult, especially in deep brain regions of freely behaving animals.

To match individual neurons across *in vivo* imaging and *ex vivo* transcriptomics in deep brain regions, we developed an approach called MIDAS (Molecular Identity with Dynamic Activity Signals). MIDAS combines one-photon Ca²⁺ imaging in the hypothalamus of freely behaving mice with three-dimensional MERFISH (Multiplexed Error-Robust Fluorescence In Situ Hybridization) (Chen et al. 2015, Fang et al., 2024) and registers the same neurons across both modalities at single-cell resolution. Combined with markerless pose estimation (Mathis et al. 2018; Pereira et al. 2022) and computational modeling of behavior and population dynamics, MIDAS reveals which functional neuronal ensembles encode the discrete motor actions and persistent states of caregiving and robustly maps each ensemble onto transcriptionally defined neuronal cell types. These assignments were validated by recording from specific cell populations using mouse driver lines. Moreover, transcriptional analysis of receptors and neuropeptides expressed by the identified cell types provides further information on how these ensembles may respond and communicate. These findings powerfully link the temporal structure of mammalian caregiving to the dynamics and molecular identity of the neurons that produce it. They also offer a generalizable strategy for registering single cells across in vivo and ex vivo modalities in deep brain regions.

## RESULTS

### Parenting unfolds as a structured sequence of discrete actions

Classical measurements of maternal care, such as the latency, duration, and bout count of distinct parenting steps describe when specific behaviors occur (Rosenblatt 1967; Numan and Insel 2003), but not how they are organized within a caregiving episode. Recently developed pose-based action classifiers (Mathis et al. 2018; Segalin et al. 2021; Pereira et al. 2022; Weinreb et al. 2024) are also poorly suited for studying parenting because a mother’s action depends on both her posture and her position relative to the pup and the nest.

To address these issues and deconstruct maternal care into precise action components, we used a classical 25-minute home-cage pup-retrieval assay by mothers as a tractable readout of parental care (Noirot 1969; Numan and Insel 2003). In this assay, discrete actions unfold within longer-lasting parental states that persist over minutes to hours (Noirot 1970; Wu et al 2014; Kohl et al 2018; Kaplan et al. 2025). A single pup was placed in the corner of the home cage furthest from the nest, and the mother’s approach, investigation, retrieval and settling with the pup were recorded (Fig. 1A). Each behavior was defined based on the geometric arrangement of adult, pup and nest rather than from posture alone. For example, “retrieval” requires the adult to carry the pup while moving toward the nest, whereas “crouching with pup” requires that adult and pup occupy the same space, irrespective of what the adult is doing (Suppl Fig. 1A, B; complete definitions in Methods). Behaviors defined in this manner are not mutually exclusive (crouching with pup may occur within adult in nest) making the ethogram nested rather than partitioned (Fig. 1B). Each session was manually annotated and some sessions were independently scored with an automated markerless pose-tracking pipeline (Suppl. Fig. 1C–G). These two approaches gave closely matching classifications, and manual annotation was used for all subsequent analyses.

**Figure 1.**
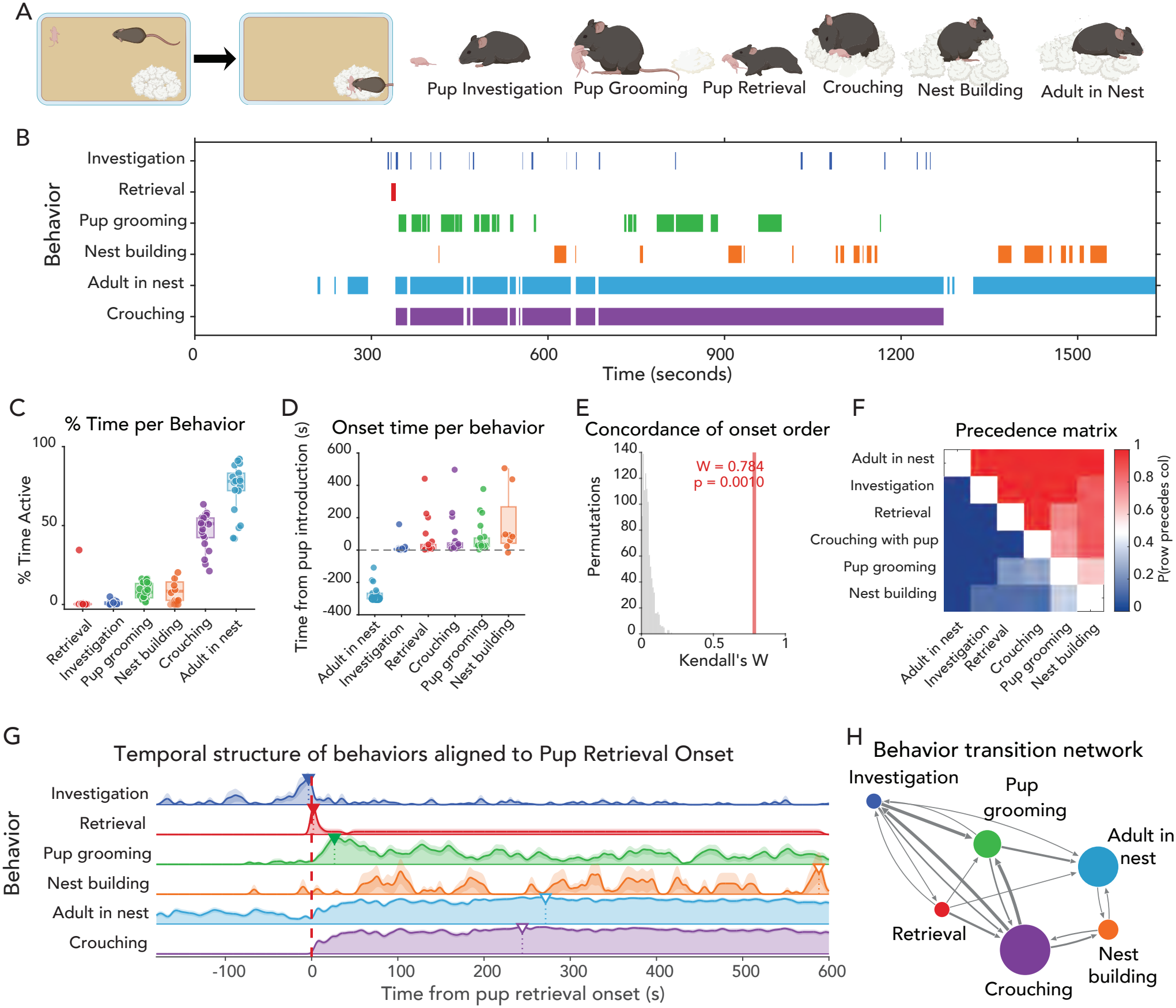
Parenting unfolds as a structured sequence of discrete actions. **(A)** Home-cage pup-retrieval assay. A single pup (P1–P4) is introduced in the corner farthest from the nest and the adult allowed to interact with it freely. Right, scored caregiving behaviors: pup investigation, pup grooming, pup retrieval, crouching with pup, and nest building. **(B)** Representative session. Each row represents one behavior; colored bars mark frames in which the behavior was scored. Behaviors are not mutually exclusive: crouching with pup falls within adult in nest. Time is measured from the start of the recording; the pup is introduced at t = 300 s. **(C)** Percentage of session time spent in each behavior. Each point is one session (n = 22 sessions from 7 mothers); box, median and interquartile range. **(D)** Time of first occurrence of each behavior relative to pup introduction (dashed line, t = 0). Adult in nest begins before pup introduction in all sessions. Each point represents one session; box, median and interquartile range. **(E)** Concordance of the onset ordering across sessions, computed over the five pup-directed behaviors. Red line observed Kendall’s *W*; gray histogram, null distribution from 1000 random permutations of ranks within session. **(F)** Pairwise precedence matrix. Each entry represents the proportion of sessions in which the row behavior began before the column behavior, computed over sessions in which both occurred. **(G)** Mean time course of each behavior aligned to pup retrieval onset smoothed with a Gaussian of width 3 seconds (dashed line, t = 0). Shading, SEM across sessions. Triangles mark the time of peak activity. **(H)** Behavior transition network. Node area is proportional to the fraction of time spent in that behavior; edge width to the transition probability between behaviors.

Across 22 sessions, times for various caregiving steps were distributed unevenly (Fig. 1C; Suppl. Fig. 1E). The mother spent most of the assay in the nest (73.6 ± 3.3%), with much of the time crouching over the pup (47.2 ± 2.4%), whereas pup grooming (8.5 ± 1.1%) and nest building (9.1 ± 2.4%) occupied considerably less time. Investigation (1.0 ± 0.3%) and retrieval (1.8 ± 1.6%) were brief and punctate, together accounting for under 3.0% of the session time.

Ordering each behavior by its median time of first occurrence relative to pup introduction revealed a reproducible progression: adult in nest (−297 s relative to pup introduction), then investigation (5 s) and retrieval (19 s), followed by crouching with pup (29 s), pup grooming (35 s) and nest building (88 s) (Fig. 1D). This order was conserved across animals (Kendall’s W = 0.793, p < 0.001, Fig. 1E) and was reproduced by the automated pipeline in 12 parenting sessions from a separate animal cohort (Kendall’s W = 0.911, p < 0.001; Suppl. Fig. 1C, G). Adult in nest began before pup introduction in 22 sessions; restricting the analysis to the subsequent five pup-directed behaviors left the ordering significant (W = 0.784, p = 0.001). This ordering is not imposed by the structure of the assay. Indeed, none of the six behaviors requires another to have occurred first: investigation bouts recur after retrieval, and a pup can be moved into the nest incrementally rather than in a single carrying bout. Precedence was correspondingly graded rather than deterministic: retrieval preceded pup grooming in 77% of sessions and nest building in 88%, crouching with pup preceded pup grooming in 73%, and pup grooming preceded nest building in 63% (Fig. 1F). Across all behavior pairs, 92% preserved the most prevalent order (94% for the automated set), indicating a reproducible tendency rather than a constraint.

Beyond their order, the behaviors had distinct time courses relative to retrieval onset: investigation peaked before retrieval, pup grooming rose immediately afterward, nest building emerged later and recurred throughout, and crouching with pup accumulated slowly over several minutes (Fig. 1G; Suppl. Fig. 1H). Transitions were correspondingly structured and dominated by exchanges with crouching with pup, which followed retrieval in 72% of transitions, pup grooming in 96% and nest building in 71%, and was itself followed by pup grooming in 64% (Fig. 1H; Suppl. Fig. 1I). Parenting behavior is therefore composed of discrete actions with strongly non-uniform usage and a reproducible temporal structure, providing a framework for relating neural activity to specific behavioral components and to the progression of caregiving.

### MPOA neurons encode parenting with a sparse, mostly single-behavior code

We virally expressed GCaMP6s in the MPOA under control of the synapsin promoter (AAV-Syn-GCaMP6s) and imaged calcium activity through a GRIN lens with a head-mounted miniature microscope. Calcium activity was recorded from 2,496 neurons across 19 sessions in 7 mothers engaged in pup care, and the six behaviors detailed above were scored (Fig. 2A). In this analysis, neurons were counted as tuned to a behavior if their activity during its bouts differed from a circularly shifted null (q < 0.05, FDR; Methods) with individual neurons possibly tuned to one or more behaviors. Pooled across all 2,496 neurons, 17.6% (95% CI, 14.6–21.1%) were tuned to investigation, 16.3% (12.4–21.1%) to retrieval, 10.6% (6.7–16.4%) to adult in nest, 9.8% (7.4– 12.9%) to pup grooming and 0.8% (0.4–1.4%) to crouching with pup, while 62.7% (60.8–64.6%) were tuned to none of the six assessed behaviors (Fig. 2B). Nest building occurred in only 6 sessions, and 1.4% (of the neurons recorded in those sessions; 95% CI, 0.7–2.6%) were tuned to it. Confidence intervals are Wilson binomial intervals corrected for between-session variability (Methods). Tuning differed in sign as well as in prevalence. For investigation, retrieval and pup grooming, almost all tuned neurons were activated versus inhibited (16.9% versus 0.7%, 15.9% versus 0.4% and 9.0% versus 0.8% of all neurons, respectively). By contrast, for adult in nest, most neurons were inhibited, (0.9% activated versus 9.7% inhibited).

**Figure 2.**
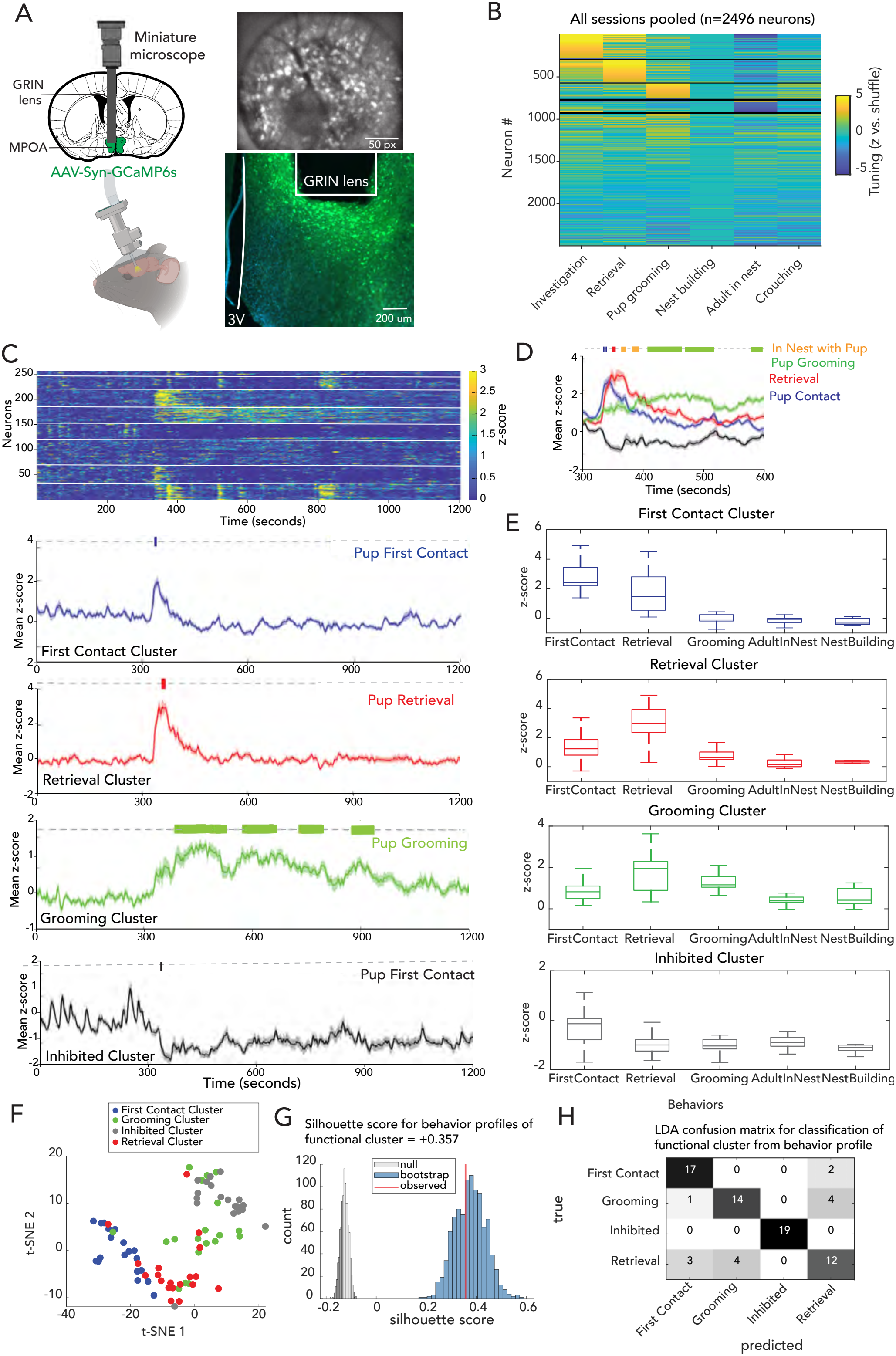
Neural activity defines a sparse representation of parenting behaviors in MPOA that resolves into four functional ensembles. **(A)** Left, GRIN lens implantation over the MPOA and microendoscopic imaging in freely behaving mice. Right, example field of view (top, maximum projection of the one-photon recording; bottom, GCaMP6s expression beneath the lens). 3V, third ventricle. Scale bar, 200 µm. **(B)** Behavior tuning of all recorded neurons, pooled across sessions (n = 2,496 neurons). Each row is a neuron, each column a behavior; color is tuning strength expressed as a z-score against a circularly shifted null. Neurons are sorted by preferred behavior and horizontal lines separate the resulting blocks. **(C)** Top, activity of all neurons from a representative session (n = 254 neurons), z-scored. Below, mean activity of each of the four functional ensembles from the same session: First Contact (blue), Retrieval (red), Grooming (green) and Inhibited (black). Colored bars above each trace mark bouts of the aligned behavior. Shading, SEM across neurons. **(D)** Mean activity of the four ensembles overlaid for the same session, with behavior bouts marked above. **(E)** Behavior profiles of the four ensembles: mean z-scored activity of each ensemble’s neurons during each behavior. Boxes, median and interquartile range across sessions; whiskers, 95th percentile. **(F)** t-SNE embedding of the per-session behavior profiles, colored by ensemble identity. Grooming and Retrieval lie closest together. **(G)** Silhouette coefficient for the four-way partition of behavior profiles. Red line, observed value (+0.357); gray, null distribution from shuffled ensemble labels (mean −0.126); blue, bootstrap distribution. p = 0.001. **(H)** Confusion matrix for linear discriminant analysis classifying ensemble identity from the behavior profile, with leave-one-session-out cross-validation. Overall accuracy 81.6% against a chance level of 25%; rows sum to 19 sessions. Most errors fall on the Grooming ↔ Retrieval axis.

Tuned populations only overlapped substantially between investigation and retrieval (Suppl. Fig. 2A). Half of the neurons tuned to one were also tuned to the other (54% of retrieval-tuned neurons and 50% of investigation-tuned neurons), 3.2-fold more than expected if the two populations were independent (95% CI, 2.9–3.5), and this overlap rested on 212 neurons tuned to both behaviors. The in-nest behaviors showed high co-tuning proportions but relied on very few neurons: pup grooming and crouching with pup shared 6 neurons (8.3-fold enrichment, 95% CI 3.8–17.8) and crouching with pup and adult in nest shared one (14.2-fold, 2.5–68.0), so these values are not as reliable. Nest building shared no co-tuned neurons with any other behavior.

Among recorded neurons, 37.3% displayed significant activity change during behavior compared to a shuffle, with individual neurons showing different levels of behavior tuning (Suppl. Fig. 2B): 23.2% of recorded neurons were tuned to exactly one behavior, 10.2% to two, 3.9% to three or more. Which behavior is underway is therefore signaled largely by which neurons are active. This contrasts with other previously recorded hypothalamic areas such as VMHvl, where *Esr1* neurons were found to show mixed behavioral selectivity and behavior readout was associated with distributed rather than selective neural activity (Remedios et al. 2017; Nair et al. 2023). The cell selectivity mode in our parenting data may generalize to other MPOA-mediated behaviors. Indeed, imaging of MPOA *Esr1* neurons during mating identified subpopulations active during specific actions, with action inferred from selective cell activity (Karigo et al. 2021; Nair et al. 2023).

Importantly, MPOA activity significantly outlasted the behavior bouts that drove it. The persistence index — mean activity in the 3–10 s after bout offset divided by mean activity during the bout — had a median of 0.90 (IQR 0.52–1.24) and exceeded 0.5 in 75% of neurons (Suppl. Fig. 2C; example single-neuron traces in Suppl. Fig. 2E). Calcium indicator kinetics alone cannot account for this observation: across 46,536 detected calcium events, transients decayed with a median time constant of 8.0 s (fastest decile 3.9 s), which over the same window predicts a persistence index of 0.46, thus representing half of the observed median value. Transients occurring during the sustained in-nest behaviors were longer than those during brief actions: nest building 13.6 s, pup grooming 11.8 s, adult in nest 11.4 s, crouching with pup 11.3 s, vs retrieval 10.7 s, investigation 10.1 s and no behavior label 10.7 s. Thus, MPOA activity persists beyond the behavior that drives it and does so most strongly during the sustained behaviors.

Altogether, MPOA activity during parenting is therefore sparse, with most tuned neurons responding to a single behavior, and brief actions activating and (adult) in-nest state inhibiting the population.

### Four MPOA activity ensembles represent distinct parenting actions

The analysis above characterized the activity of the imaged population one behavior at a time. To best identify functional units within the population, we used a different analytical approach in which neurons were grouped by the time-dependent profiles of their activity, independent of the ethogram, and their activity during behavior profiles were then used to define each group functionally. We clustered neurons by the time course of their activity in the first 300 s after pup introduction using k-means clustering. This analysis yielded eight temporally distinct response types within each session (Fig. 2C, D; Suppl. Fig. 2D), four of which peaked at a distinct point in the parenting sequence. These four ensembles are named below based on the behavior profiles that define them (Fig. 2E); example neurons from each ensemble in one session, with the concurrent behavior, are shown in Suppl. Fig. 2E. A first-contact ensemble showed a sharp response peak at the mother’s first contact with the pup; a pup retrieval ensemble peaked around retrieval; a pup grooming ensemble showed sustained elevated activity aligned most strongly to grooming and to parental actions more broadly; and an inhibited ensemble was suppressed for minutes following pup contact. These four ensembles recurred with the same activity time course and the same alignment to a behavioral event in independent sessions and animals, with an ensemble defined in one session recognized in another. We focused on these four recurrent ensembles for the remainder of the study. Together they accounted for 1,310 of the 2,496 recorded neurons, approximately half of the population.

The remaining 1,186 neurons fell into four less defined response types (unlabeled), which were assigned confidently within sessions (Suppl. Fig. 2F) but lacked a reproducible relationship with behavior across sessions, possibly reflecting variables that were not measured, such as the mother’s physiological or motivational state, or tracking processes that vary between sessions such as arousal, locomotion or hunger. Subsequent analyses were therefore restricted to the four ensembles described earlier that displayed consistent behavioral correlates.

We next characterized each ensemble functionally by its behavior profile and the mean activity of its neurons across the annotated behaviors (Fig. 2E). Each neuron’s trace was z-scored over the whole session and the z-scored traces of all neurons in a cluster were averaged to give one mean trace per cluster per session. For each behavior, we averaged that mean trace over all frames annotated with the behavior, yielding one value per cluster, behavior, and session. Each box in Fig. 2E shows the distribution of these values across sessions, with medians. All four cluster profiles were graded rather than exclusive, responding to several behaviors with different weights. The first-contact ensemble responded most at initial contact (median z = +2.4 mean z-score) with a secondary response at retrieval (+1.5) and otherwise near-baseline activity prior to pup introduction. The retrieval ensemble responded most at pup retrieval (+3.0), with a weaker response at first contact (+1.2). The grooming ensemble was broadly and durably engaged across retrieval (+2.0), grooming (+1.2), first contact (+0.8) and time in the nest (+0.4). The inhibited ensemble was suppressed across all sustained parenting behaviors (−0.9 to −1.1) but near baseline at the moment of contact (−0.15), indicating that its suppression builds over the seconds-to-minutes of pup interaction rather than being locked to the contact event. Nest building was the only behavior with no corresponding ensemble within the imaged area, consistent with studies placing nest-building neurons outside the medial preoptic area (i.e. in lateral hypothalamus, Edinger-Westphal nucleus and lateral preoptic area (Sotelo et al. 2022; Topilko et al. 2022; Tagawa et al. 2024)).

Importantly, these four ensembles represent statistically separable groups of behavior response profiles. In a low-dimensional view of each ensemble’s behavior-response profile, the four occupied visually distinguishable spaces with some overlap, with grooming and retrieval closest together (Fig. 2F). Across a panel of separability tests, the four-way structure was highly significant (silhouette +0.357 versus a shuffled null of −0.126, p = 0.001; Fig. 2G) across sessions, and a leave-one-session-out classifier assigned 81.6% of held-out sessions to the correct ensemble, far above the 25% chance level (Fig. 2H). The inhibited ensemble was perfectly classified (19/19 sessions) and first contact nearly so (17/19), while most mistakes (8 of 14) fell along the grooming ↔ retrieval axis — the same pair that was the least separable in the profile space, consistent with these two representing overlapping but still distinguishable motifs.

The clustering was also reproducible at the level of individual neurons (Suppl. Fig. 2F). The grooming ensemble contained the most reproducibly assigned neurons (53% of its neurons above a stability threshold of 0.8, see methods), while the other three were more modest (∼45% confident). Nearest-neighbor cluster identity consistency exceeded its shuffled null at every number of neighbors (k) tested (Suppl. Fig. 2G). Lacking a null model for the stability measure itself, we take these as indicating that the ensemble assignment is reproducible within a session.

Imaging MPOA neurons during parenting in fathers and experienced virgin females showed that the same clusters were identified across sex and reproductive state, with conserved behavioral associations (Suppl. Fig. 2H-I). Fewer clusters were confidently identified in virgin females and fathers than in mothers, in which all four ensembles were detected in 17 of 19 sessions; the inhibited ensemble was recovered in every session of all three groups (mothers, fathers, virgin females), whereas the other three ensembles were recovered in only some sessions (Suppl. Fig. 2I). In virgin females this representation improved with experience: clusters were better resolved in experienced than in naive animals (p = 0.027; Suppl. Fig. 2J) indicating more stable representation.

Thus, we identified four activity ensembles as distinct, reproducible functional motifs of parenting behavior in the MPOA, each aligned to a different component of care giving and robust both across animals and across their constituent neurons. These ensembles are detectable across sex and state and stabilize with experience.

### Ensemble activation anticipates behavior and follows a consistent order

Having defined four activity ensembles in relationship with parenting behavior, we next explored how ensemble activity was timed relative to caregiving actions. For this purpose, we determined the activation onset of each ensemble in every session — the first sustained threshold crossing relative to the pre-pup baseline (Methods) (Fig. 3A).

**Figure 3.**
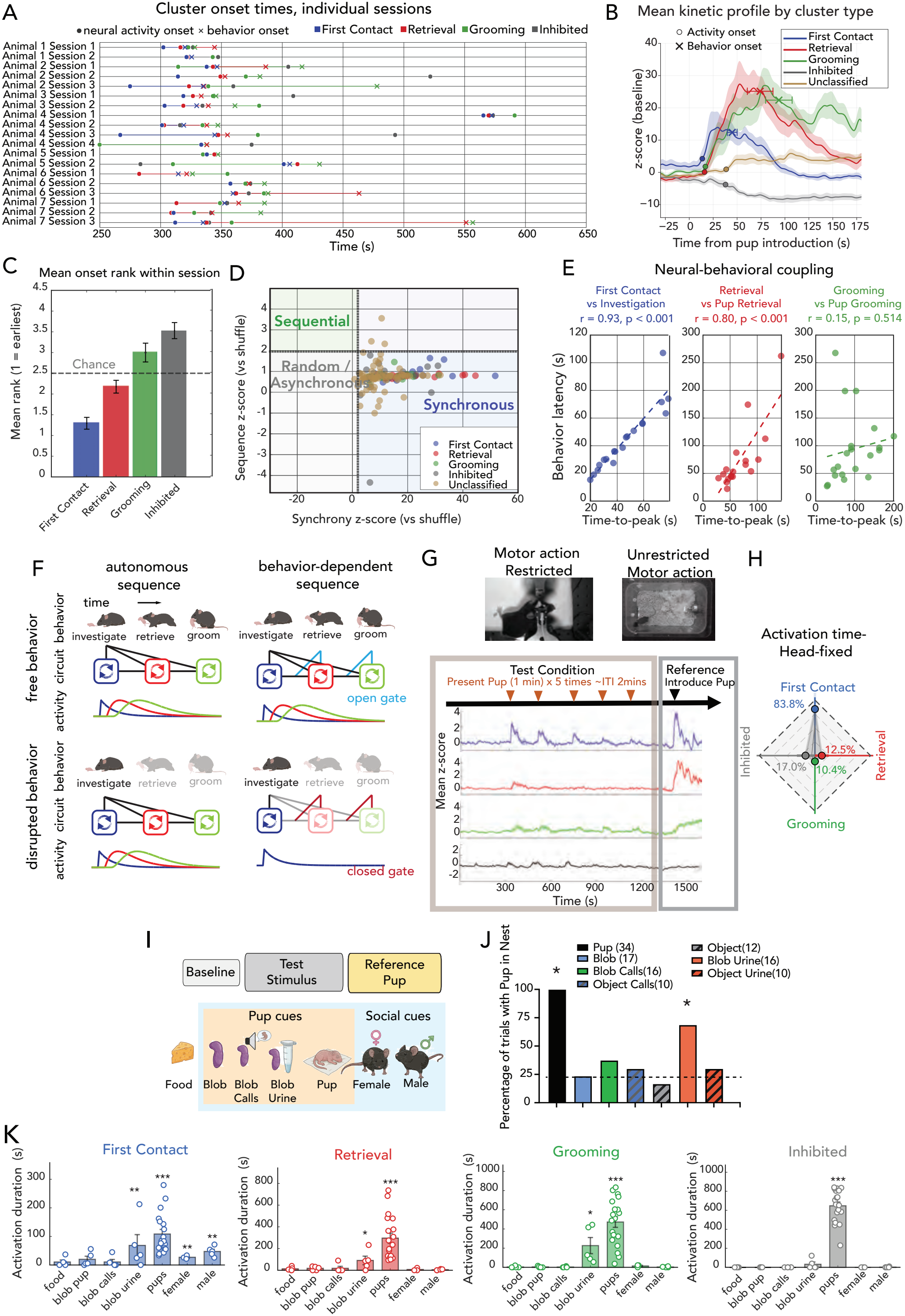
Ensemble activation anticipates behavior, follows a fixed order, and depends on pup cues and caregiving actions. **(A)** Activation onset of each ensemble (filled circles) and first occurrence of the matching behavior (crosses) for every session. Rows are sessions, grouped by animal. Colors as in (B). **(B)** Mean kinetic profile of each ensemble aligned to pup introduction (dashed line, t = 0). Shading, SEM across cluster instances. The four ensembles differ in rise slope, width and sustainment. Filled circles, activity-onset time of each ensemble mean activity. ×, mean (± SEM across sessions) first-occurrence latency of the matching maternal behavior (Investigation, Pup Retrieval, Pup Grooming). **(C)** Mean onset rank of each ensemble across the 17 of 19 sessions in which all four were detected. Dashed line, chance rank of 2.5. Error bars, SEM. Kendall’s *W* = 0.574, p < 0.0001. **(D)** Synchrony and sequence z-scores for every ensemble activation (n = 118 activations), each computed against a null in which neuron traces were circularly shifted independently. All activations fall in the high-synchrony, low-sequence region and the high-sequence quadrant is empty. **(E)** Relationship between each ensemble’s time-to-peak and the latency to its corresponding behavior, one point per session: First Contact versus first investigation (r = 0.93, p < 0.001), Retrieval versus pup retrieval (r = 0.80, p < 0.001) and Grooming ensemble versus pup grooming (r = 0.15, p = 0.514). Dashed lines, linear fits. **(F)** Two circuit models and their predictions. In an autonomous sequence, inter-ensemble drive carries the order forward, so the full sequence persists when behavior is disrupted. In a behavior-dependent sequence, execution facilitates the transitions, so disrupting behavior weakens downstream recruitment. **(G)** Motor-restricted assay. Top, head-fixed (restricted) and freely moving (unrestricted) conditions. Below, mean ensemble activity during five 1-min pup presentations (test condition, ∼2 min inter-presentation interval) followed by an unrestricted reference presentation. **(H)** Activation duration of each ensemble under motor restriction, expressed as a percentage of its activation in the unrestricted reference condition. First Contact is largely preserved (83.8%) while the downstream ensembles are sharply reduced. **(I)** Activation duration of each ensemble in response to each stimulus. Each point is one session; each session comprised a single presentation of one stimulus. Bars, mean ± SEM. Asterisks mark activation significantly greater than to the blob, which serves as the negative control (two-sample t-test): *p < 0.05, \*\***p < 0.01,** ***p < 0.001.

For the three ensembles with a behavioral counterpart, we compared each neural activity onset with the first occurrence of the matching behavior: activation after the behavior would suggest a response to the executed action, activation concurrent with behavior would imply a motor-execution signal, and activation before behavior would imply a preparatory state or response to sensory stimuli presentation. Our data show that neural activity onset before behavioral onset in almost every session — 18/19 for First Contact, 17/19 for retrieval, 16/19 for Grooming — by a median of 16 s, 21 s and 13 s respectively (Fig. 3A-B; Suppl. Fig. 3A). Importantly, the leads of neural activity onset over behavior/motor actions are two orders of magnitude larger than the temporal resolution of the behavior annotation and therefore do not arise from how behavioral onset is defined. Moreover, because slow kinetics of activity indicator could delay measured neural onsets, the true lead is likely even larger. Activity ensembles are therefore engaged before the caregiving actions they accompany, placing them upstream of behavioral execution. These latencies rule out activation as a motor correlate of the parenting behavior, but they do not by themselves distinguish an internally generated drive from a response to pup cues that precede the action — a cue-locked ensemble such as First Contact would happen before investigation trivially — a distinction we will return to below by isolating the pup’s sensory components and by restricting behavioral execution.

We next analyzed the order in which the ensembles themselves become active. If each activity ensemble was driven by its own trigger, the relative timing of the different activity ensembles should vary from session to session. A reproducible order would instead suggest that the four ensembles are temporally coupled, although order alone cannot distinguish coupling within the circuit from a common set of inputs that is itself ordered in time. After sorting the activity ensembles by onset within each session (Fig. 3B, C), we found that in the 17 of 19 sessions in which all four ensembles were detected, the onset ranking First Contact → Retrieval → Grooming → Inhibited recurred with mean ranks of 1.4, 2.1, 3.0 and 3.5, which are all distinct from the chance value of 2.5 (Kendall’s *W* = 0.574, p < 0.0001; Fig. 3B). First Contact preceded every other ensemble in 79–94% of sessions, and the only ambiguous pair was Grooming versus Inhibited (65%), which fall close together at the end of the sequence (Suppl. Fig. 3A). The same ordering was obtained from a threshold-free measure: the time-to-peak of each ensemble’s mean kinetic profile (and time-to-trough for the Inhibited ensemble, whose response is a long lasting negative deflection) was 46 s, 67 s, 95 s and 108 s respectively (Fig. 3B; Suppl. Fig. 3B), suggesting that the ranking does not depend on the onset criterion. Because the caregiving actions themselves occur in a reproducible order (Fig. 1F), an ordered neural sequence may be inherited from the behavior it accompanies rather than reflecting the circuit structure. However, the finding of anticipated activity compared to behavior onset, as described earlier, argues against this interpretation, since a sequence that precedes the actions cannot be a readout of these actions.

The late rank of the Inhibited ensemble could result from the slowness of its dynamics rather than from a late onset. All four ensembles are scored identically, but a first-threshold-crossing criterion conflates the onset time with how quickly the activity develops. Thus, a slowly changing activity signal crosses threshold later even when it starts at the same time than a fast evolving one. Inhibited activity begins to fall shortly after the mother contacts the pup, but the activity develops slowly with a time-to-trough 108 s and full width 153 s, against 46 s and 21 s for First Contact (Fig. 3B; Suppl. Fig. 3B). Accordingly, the slow trace crosses the onset detection threshold well after the sharp transients that precede it. Since the ensembles were defined from the clustering of activity in the 300 s after pup introduction, some time-locking of activity of the ensembles to pup introduction is expected. However, the clustering does not constrain when each ensemble responds. Therefore, the finding that the four ensembles respond at distinct latencies from pup introduction in a consistent order is not an artifact of clustering.

### Ensembles act as co-active units with distinct kinetics

Within an ensemble, neuronal activity could tile to represent time in a fixed order, as found with hippocampal time cells and songbird premotor sequences (Pastalkova et al. 2008; MacDonald et al. 2011; Hahnloser et al. 2002; Long et al. 2010; Harvey et al. 2012), or be co-active. The two are ends of a continuum rather than alternatives, but where an ensemble resides determines how it can be modeled. If activity tiles time, the ensemble is better described as a segment of one continuous trajectory, and its neurons cannot be collapsed into a single variable without losing the ordering that carries information. If its neurons are largely co-active, the ensemble’s activity is captured by one time-varying amplitude, which would allow us to treat it as one node in the circuit models we test below.

We therefore quantified, for every ensemble activation, how strongly its neurons co-varied (mean pairwise zero-lag correlation) and how cleanly they could be ordered by peak time (sequence index), comparing each against a null in which every neuron’s trace was circularly shifted by an independent random offset (Methods). This analysis revealed that none of the 118 activations, in any ensemble, was classified as sequential: all fell in the high-synchrony, low-sequence region, with the high-sequence quadrant left empty (Fig. 3D, Suppl. Fig. 3C). This finding suggests that, within the temporal resolution of calcium imaging, the neurons of an ensemble are co-active rather than time-tiling. One caveat is that the standard test of a neural sequence — whether the same ordering recurs across repeated trials — is not available here, because each session contains a single pup introduction and therefore a single realization of the behavior. The sequence index thus tests whether neurons are cleanly ordered within an activation, not whether any such ordering is reproducible.

Co-activation was not uniformly tight across all clusters. The spread of neuronal peak times varied more than threefold across ensembles (Kruskal–Wallis p = 1.5 × 10⁻⁸). Retrieval neurons were most tightly co-active, followed by First Contact, Grooming, and Inhibited. Mean pairwise correlation ranked the ensembles in the same order (0.59 for retrieval to 0.23 for inhibited). Averaged across all 19 sessions, the ensemble profiles retained the shapes seen in the single-session example of Fig. 2C, D (Fig. 3B): First Contact was brief and transient, Retrieval rose steeply into a plateau, Grooming rose gradually into a broad sustained response, and Inhibited developed slowly into a suppression that persisted longest; activity onset preceded behavior onset for each ensemble. These kinetics span more than an order of magnitude and exceed the timescale of the Ca^2+^ indicator, whose transients have a median width of 11 s and decay constant of 8 s (Fig. 2) and are thus not imposed only by the slow measurement kinetics (Suppl. Fig. 3B; Suppl. Table 1). These characteristic kinetics are therefore a reproducible property of each ensemble across animals, not of a single recording.

Ensemble kinetics also tracked behavioral timing across sessions. Sessions in which an ensemble peaked sooner were sessions in which the corresponding action began sooner. First Contact peak time correlated with latency to first pup investigation (r = 0.93, p < 0.001) and Retrieval cluster activity peak time correlated with latency to pup retrieval (r = 0.80, p < 0.001; Fig. 3E). The relationship did not hold for Grooming cluster activity with pup grooming behavior (r = 0.15, p = 0.51), which is expected for a sustained state with no sharply defined first occurrence. This is a correlation across sessions and does not establish that ensemble kinetics determine behavioral timing.

### Restricting motor execution preserves First Contact but breaks the downstream sequence

A reproducible activity sequence could arise in several ways that cannot be distinguished by observation alone. The sequence could be autonomous, such that each ensemble recruits the next once the first ensemble is triggered; the ensembles could be independent, with each launched by its own input occurring in a timed order; or the transitions could require the caregiving actions themselves. Computationally, independent clusters and all-to-all-interaction models can fit the single-trial dynamics equally well, so separating them requires perturbing the sequence rather than observing it. Because the population resolves into a few consistent functional clusters, with tight timing within each and variable intervals between them, we framed this question at the level of an effective circuit defined by the interactions between those clusters (Fig. 3F). These interactions can subsume different underlying mechanisms, from fast synaptic transmission to slow extra-synaptic neuromodulation, which cannot be separated from dynamics alone.

Whether the drive that carries the sequence forward is internal or external to the circuit, or both, defines models spanning the classical accounts of instinctive behavior as an internally generated program or as a chain of externally released acts (Craig 1918; Tinbergen 1951) (Fig. 3F). In an autonomous sequence, inter-cluster drive carries the order forward on its own, so the full First Contact → Retrieval → Grooming sequence should persist even if the mother cannot complete the actions. In a behavior-dependent sequence (an “open gate”), behavioral execution facilitates the transitions between clusters, thus blocking the behavior should weaken, but not entirely abolish, downstream recruitment. In a behavior-driven sequence (a “closed gate”), without execution the gate stays closed and each cluster is engaged only by its own action, thus blocking the behavior should leave only the earliest, stimulus-locked cluster (First Contact) active.

To test these scenarios, we presented a pup while restricting the mother’s ability to execute parenting actions (a motor-restricted, head-fixed condition with the pup presented for 1 min, 5 times, ∼2 min apart); an unrestricted reference in which the pup was freely available was used to classify the clusters into the four functional identities, and the two conditions were compared. (Fig. 3G). In the unrestricted condition the clusters showed the canonical First Contact → Retrieval → Grooming → Inhibited sequence described above, with First Contact driving the downstream ensembles and Inhibited receiving only incoming influence (Suppl. Fig. 3D).

Restricting motor execution preserved the entry point of the circuit but broke the cascade. First Contact still engaged strongly, at 83.8% of its reference activation, whereas the downstream ensembles were sharply reduced. Retrieval was reduced to 12.5% and Grooming to 10.4%, with the Inhibited ensemble reaching 17.0% of its reference activation (Fig. 3H). The forward edges or directional influence that define the canonical sequence collapsed: First Contact → Grooming fell from 0.79 to 0.17 and First Contact → Retrieval from 0.89 to 0.09. Rather than First Contact driving the sequence, the surviving edges pointed back into it (Grooming → First Contact 0.83), and the Inhibited ensemble was effectively disconnected from the circuit (Suppl. Fig. 3D). Head-fixation therefore leaves the pup-sensing entry point intact but blocks the conversion of that signal into the ordered downstream sequence. This finding rules out a purely autonomous sequence (such as in songbirds during singing), in which the full order would have persisted, and places the circuit between the behavior-dependent and behavior-driven models. That Retrieval and Grooming ensembles were still engaged, if weakly, which favors the behavior-dependent (open-gate) over the behavior-driven model.

### All four ensembles are pup-driven, with First Contact broadly tuned to social cues

Because the observed activity ensembles emerge before the behaviors they accompany (Fig. 3A, B), sensory cues from the pup most likely provide the initial trigger. We therefore decomposed the pup signal into its component cues — a silicone blob in the shape of a pup torso, pup urine, and pup calls — and presented these alone and in combination, alongside food and adult conspecifics (Fig. 3I).

In behavioral assays, only the pup itself and the blob carrying pup urine were retrieved to the nest above chance (n = 34 and n = 16; Fig. 3J). Across stimuli, all four ensembles were activated most strongly and specifically by pups (Fig. 3K; Suppl. Fig. 3E). First Contact was the most broadly tuned: in addition to pups, it was significantly activated by both female and male conspecifics and by pup urine on the blob, consistent with a general first-contact detector that responds to social and olfactory information. The Retrieval and Grooming ensembles were largely pup-specific, with only a significant additional response to pup urine on the blob, and the Inhibited ensemble was only activated by pups.

This tuning pattern adds a second, independent argument against an autonomous sequence model. Adult females and males robustly activated First Contact yet left every downstream cluster silent: a strong First Contact response on its own was therefore not sufficient to launch the cascade. Were the sequence autonomous, these social cues should have propagated downstream, which they did not.

Together, these experiments indicate that the parenting sequence is not a self-running chain: a broadly tuned First Contact ensemble detects the pup and other social and odor cues and forms the entry point of the circuit, but the ordered recruitment of the downstream ensembles requires pup-specific cues and the caregiving actions they evoke — consistent with a behavior-coupled (gated) rather than an autonomous circuit.

### MIDAS connects behavior-specific neuronal activity to transcriptomic state

We next sought to determine the neuronal cell type composition of the four activity ensembles. In previous studies, expression of the immediate-early gene *Fos* induced during caregiving identified galanin- and Calcr-expressing MPOA (MPOA^Gal/Calcr^) neurons and few other less defined neuronal populations as recruited during parental behavior (Lonstein et al., 2000, Tsuneoka et al., 2013, Wu et al. 2014; Moffitt et al. 2018; Kohl et al. 2018, Yoshihara et al., 2021, Mei et al., 2024, Rogers et al., 2026). However, *Fos* expression provides an incomplete measure of neural activity: its induction varies across cell types, depends on the temporal pattern of the activity, and integrates over tens of minutes, hence lacks sensitivity and time resolution to dissect the order and kinetics of all coordinated neuronal activities involved in behaviors. It also cannot report inhibition, leaving populations such as the Inhibited ensemble invisible. It is therefore unclear whether *Fos* and calcium imaging measurements would identify the same neuronal populations. Moreover, a more fundamental question remains on whether each of the activity ensembles identified above corresponds to one, few, or no identifiable molecularly defined cell types.

Answering these questions requires matching neurons across two distinct types of measurements, activity-based and molecular, that differ in resolution, depth, and orientation, and size of field of view, which is particularly difficult in deep brain regions of a freely behaving animal. This issue prompted us to develop a new approach named MIDAS (Molecular Identity with Dynamic Activity Signals), which records single-neuron activity by one-photon calcium imaging and assigns a molecular identity to recorded neurons using MERFISH performed on the same tissue. MERFISH is a single-cell transcriptome imaging method (Chen et al, 2015) that has been used to identify molecularly defined cell types and map their spatial organization in the brain (Moffitt et al., 2018, Zhang et al, 2021, Fang et al. 2022, Zhang et al. 2023, Allen et al, 2023, Cohen et al, 2026). Here, we use a specialized MERFISH implementation that allows imaging of tissue up to 200 µm in thickness compared with the typical 10 uM (3D-MERFISH; Fang et al., 2024), so that cells captured in the one-photon recording remained within a single section and were minimally deformed or lost during sectioning. As further detailed below, the two modalities were registered through the local microvasculature and nuclear architecture, endogenous features on the scale of individual cells (Fig. 4A). Because MIDAS uses these intrinsic landmarks preserved in 100 µm thick tissues, the registration procedure doesn’t require introduction of additional transgenic fiducial cells (Bugeon et al., 2022, Prankers, Shinn et al., 2026) or specialized hardware during standard calcium imaging and vibratome sectioning (Wang et al., 2026).

**Figure 4.**
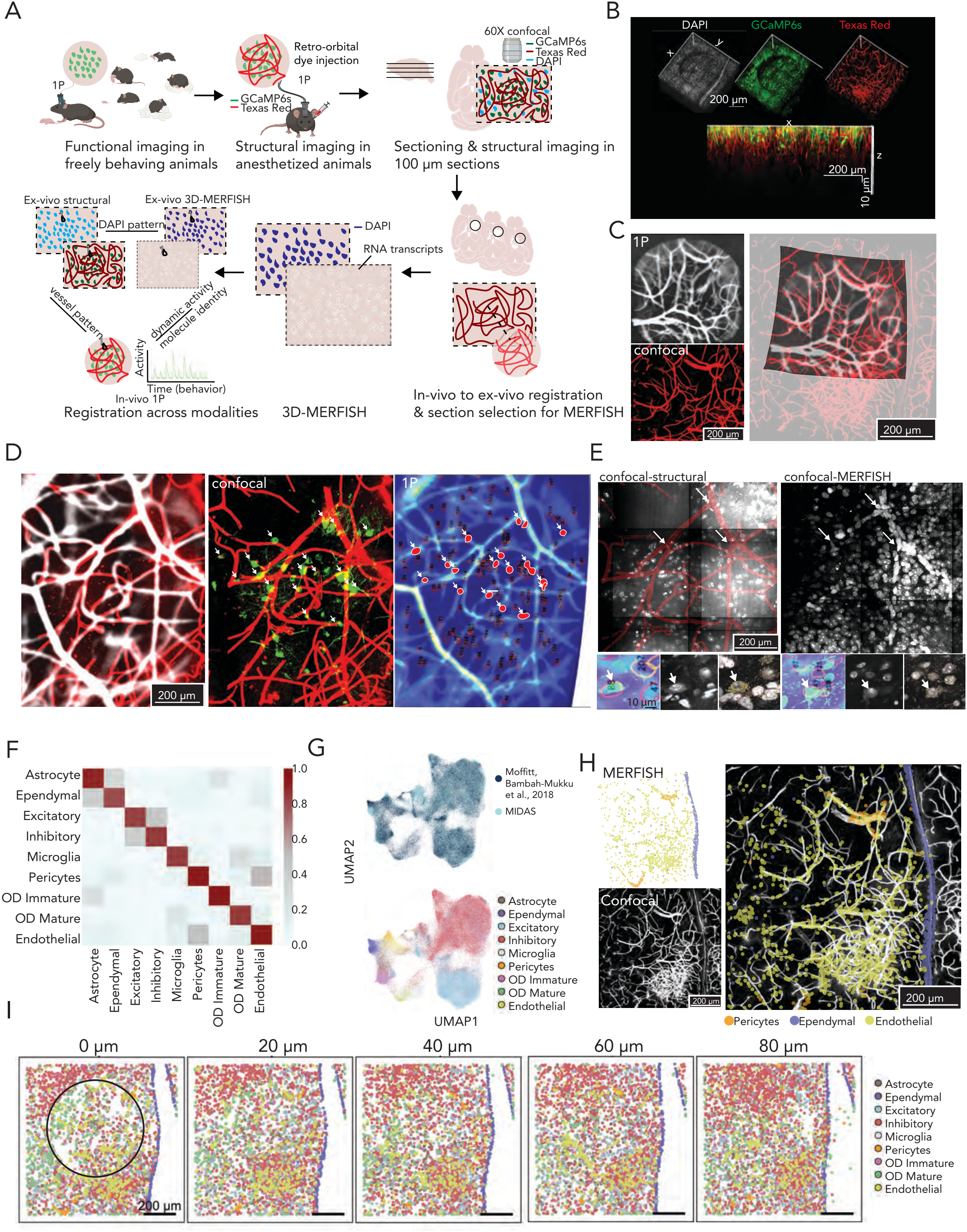
MIDAS assigns molecular identity to individual activity-imaged neurons. **(A)** MIDAS workflow. Functional one-photon imaging of GCaMP6s in freely behaving animals is followed by structural imaging of microvasculature in the same field under anesthesia after retro-orbital injection of a vascular dye. Brains sectioned horizontally at 100 µm were imaged by confocal microscopy in three channels (GCaMP6s, microvasculature, and DAPI), and sections containing recorded neurons are selected for MERFISH imaging of 156 genes alongside DAPI, by comparing in vivo and ex vivo vascular patterns. Registration across modalities uses the local microvasculature and the nuclear (DAPI) pattern as endogenous fiducials. **(B)** Three-dimensional image of an example 100-µm-thick ex vivo section. Top, reconstructed volumes showing DAPI (gray), GCaMP6s (green), and Texas Red-labeled vasculature (red), acquired using 405-, 488-, and 560-nm excitation, respectively. Bottom, merged *x–z* orthogonal view showing the three signals throughout the section depth. Scale bars as indicated. **(C)** Vascular registration across imaging modalities. Top left, in vivo one-photon vascular pattern (white); bottom left, corresponding ex vivo tissue section imaged by confocal microscopy (red). Right, overlay of the two vascular patterns after applying a two-dimensional polynomial transformation to correct optical distortions introduced by the GRIN lens. Scale bars, 200 µm. **(D)** Single-cell registration across in vivo and ex vivo imaging modalities. Left, registered vascular patterns from one-photon imaging (white) and confocal imaging (red). Middle, merged image of GCaMP-expressing cells (green) and vasculature (red) acquired during structural imaging; cells successfully registered to their counterparts in the corresponding in vivo one-photon image are indicated by white arrows. Right, in vivo one-photon vascular image (white) overlaid with cell boundaries (red) identified from calcium activity during in vivo imaging. Cells identified in the corresponding confocal image are shown in red with white outlines and indicated by white arrows. Scale bar, 200 µm. **(E)** Registration between confocal structural imaging and MERFISH imaging. Top left, an overlay of the nuclear signal (white) and vascular pattern (red) acquired simultaneously during confocal structural imaging. Top right, the same field of view after MERFISH processing, in which the Texas Red vascular signal and protein fluorescence have been cleared; the nuclear signal is shown in white. Arrows indicate corresponding landmarks identified in both images. The vascular pattern can also be recognized from the spatial arrangement of endothelial cells in the MERFISH image. A detailed annotation of the landmarks used for the registration of this step can be seen in Supp. Fig. 4A. Scale bar, 200 µm. Bottom, two examples of single-cell registration shown at higher magnification across three consecutive images. For each example, the left image shows the GCaMP6s signal in a 1 µm frame identified during confocal structural imaging overlaid with the corresponding cell boundary identified in the ∼30 µm composite in vivo one-photon image after transformation. GCaMP-positive cells that appear empty in the composite correspond to cells visible in other frames of the confocal frames stack. GCaMP-positive cells outside the 1P ROI boundaries were inactive during recording and therefore were not detected in the activity-based 1P analysis. The middle image shows the same cell’s nuclear signal (DAPI) acquired during structural imaging of uncleared tissue. The right image shows the corresponding cell in the MERFISH image after gel embedding and tissue clearing as part of MERFISH biochemistry, with DAPI shown in white and transcript molecules shown as dots colored according to transcript identities. Cells do not always appear in the same z-frame in the structural and MERFISH images due to nonuniform tissue compression following gel embedding and lower efficiency of DAPI staining prior to tissue clearing. Despite local differences in cell shape associated with gel embedding and MERFISH processing, the cellular neighborhoods and overall spatial relationships are preserved, enabling successful registration across structural and MERFISH imaging. Both examples are shown in the same order. Scale bar, 10 µm. **(F)** Heatmap showing the correlation between the mean expression profile of each cell class in the MIDAS dataset following label transfer and the corresponding cell class in the reference dataset (Moffitt et al., 2018). The color bar indicates the Pearson correlation coefficient. **(G)** UMAP visualization of cells from the MIDAS and reference datasets in a shared Harmony-corrected embedding, colored by dataset (top) or cell class (bottom). **(H)** Spatial correspondence between transcriptomic cell classes and the vascular pattern in a representative sample. Top left, cells classified as pericytes, endothelial cells or ependymal cells based on their transcriptomic profiles. Bottom left, the vascular pattern labeled with Texas Red during confocal structural imaging of the same sample. Right, overlay of the two images showing that the spatial arrangement of endothelial cells, pericytes, and ependymal cells closely matches the vascular pattern. Scale bar, 200 µm. **(I)** Spatial distribution of annotated cell classes in a representative sample, shown in five consecutive 20-µm-thick intervals along the *z* axis. Each image displays the cells within one 20-µm-thick slab, together spanning the full 100-µm section. The circle marks the imprint of the GRIN lens. Scale bar, 200 µm.

In this multi-modal measurement, functional imaging in freely behaving animals was followed by structural imaging of microvasculature of the same field under anesthesia, after retro-orbital injection of the vascular dye Texas Red, enabling us to capture GCaMP-expressing neurons together with the surrounding vasculature in a three-dimensional *in vivo* stack (Fig. 4A). Brains were then perfused, sectioned at 100 µm, and imaged by confocal microscopy in three channels — GCaMP, vasculature (Texas Red), and nuclei (DAPI) — yielding a three-dimensional *ex vivo* structural volume (Fig. 4B). Comparing the *in vivo* and *ex vivo* vascular patterns identified the sections containing the recorded neurons (Fig. 4C), allowing 3D MERFISH to be performed on the identified sections.

Image registration proceeded through two complementary landmark systems (Fig. 4A, C–E). The distinctive microvascular pattern from the *in vivo* one-photon field was aligned to the *ex vivo* structural volume, after which active cells identified *in vivo* were matched to GCaMP-positive cells in the structural volume (Fig. 4C, D); nuclear (DAPI) patterns were then used to align the structural and MERFISH volumes in three dimensions at single-cell resolution (Fig. 4E, Suppl. Fig. 4A). Together these steps matched 43 ± 16% of active cells identified *in vivo* to their transcriptionally profiled counterparts in intact tissue with a precise spatial position (Fig. 4D, E) with remaining cells not registered for various technical reasons (Methods). Imaging registration and cell matching were further increased by an automated matching algorithm that found unique matches for 60± 14% of cells and reproduced the manual assignment for up to 64.2.% of cells.(Methods).

### MERFISH identification of imaged MPOA neurons

We performed MERFISH across 7 animals (mothers) and profiled 238,845 cells, using a previously validated 156-gene panel with minor modifications, covering markers of the major cell classes, neuropeptides, hormone and neurotransmitter receptors, steroid hormone genes, transcription factors, and cell-type markers derived from scRNA-sequencing (Moffitt et al., 2018, Supplementary Table 2). Cells were segmented based on nuclear (DAPI) and total-mRNA signal (Cellpose; Stringer et al., 2021). Expression profiles correlated strongly between replicates (R = 0.75–0.95; Suppl. Fig. 4B) and with previous measurements of the same region (Moffitt et al., 2018; Fang et al., 2024; R = 0.75–0.91; Suppl. Fig. 4C).

Cell-type labels were transferred from a previously published dataset covering the same region (Moffitt et al., 2018; hereafter called reference dataset), after batch correction, using a canonical correlation analysis (CCA)-based approach (Korsunsky et al., 2019; Stuart et al., 2019, Liu et al., 2021, Zhang et al., 2023; Methods). All major cell classes of the region were recovered, and the expression profile of each correlated strongly with its reference counterpart (Fig. 4F); cells of the same identity from the two datasets co-localized in a shared embedding (Fig. 4G). The imaged region comprised 56 ± 6% non-neuronal cells, predominantly astrocytes, mature oligodendrocytes and endothelial cells, and 44 ± 6% neurons, of which 70 ± 7% were inhibitory and 30 ± 7% excitatory, with consistent composition across replicates (Suppl. Fig. 4D).

Cells classified as pericytes, ependymal and endothelial by their transcriptomic profile reproduced the vascular pattern captured by the blood-vessel stain in the structural volume (Fig. 4H); ependymal cells lined the third ventricle (Moffitt et al., 2018), and the remaining cell types were homogeneously distributed across the imaged region (Fig. 4I; Suppl. Fig. 4E). Cell-type composition and average gene expression were comparable under and outside the GRIN-lens region (R = 0.96; Suppl. Fig. 4F, G), with only a slight, non-significant enrichment of microglia and oligodendrocytes under the lens in about half the samples, consistent with mild residual healing around the implant rather than altered tissue. MIDAS is therefore able to robustly recover the spatially resolved transcriptomic identity of cell populations after functional imaging without detectably perturbing the tissue.

### MERFISH resolves expected neuronal clusters and assigns identity to recorded neurons

To identify neuronal subtypes transcriptionally, we assigned each neuron to a finer cluster using the same label-transfer strategy, restricting the reference to clusters characteristic of the imaged region: those more abundant inside the imaged area than outside it, together with clusters exceeding a median of 10 cells per slice that had previously shown preferential activation during parenting (Moffitt et al., 2018). This yielded 8 inhibitory clusters (I-7, I-10, I-11, I-12, I-14, I-15, I-16, I-34) and 5 excitatory clusters (E-7, E-8, E-12, E-15, E-17) (Fig. 5A and description below). The transferred clusters recapitulated both the key molecular markers and the global expression profiles of their reference counterparts, with the highest correlations falling along the diagonal of the reference-versus-MIDAS matrix (Fig. 5A). Among the inhibitory clusters, I-14 and I-16 showed the strongest Galanin (*Gal)* expression; I-14 additionally expressed Calcitonin receptor (*Calcr)* and Bombesin receptor subtype 3 (*Brs3)*, whereas I-16 co-expressed *Tyrosine hydroxylase* (*Th*). I-10 was enriched for Corticotropin-releasing hormone (*Crh)*, and I-12 expressed Neurotensin (*Nts)*. The reproductive hormone receptors Estrogen receptor 1 (*Esr1),* Prolactin receptor (*Prlr)* and Progesterone receptor (*Pgr)* were prominently co-expressed in E-8, I-11, I-12 and I-14; *Esr1* was also enriched in I-15 and I-34, whereas *Prlr* and *Pgr* were prominent in E-12. Among the excitatory clusters, E-8 and E-12 showed the strongest Melanocortin 4 receptor (*Mc4r)* expression and were distinguished by CART prepropeptide (*Cartpt)* and cAMP responsive element binding protein 3-like 1 (*Creb3l1)* in E-8 versus *Calcr* and *Brs3* in E-12.

**Figure 5.**
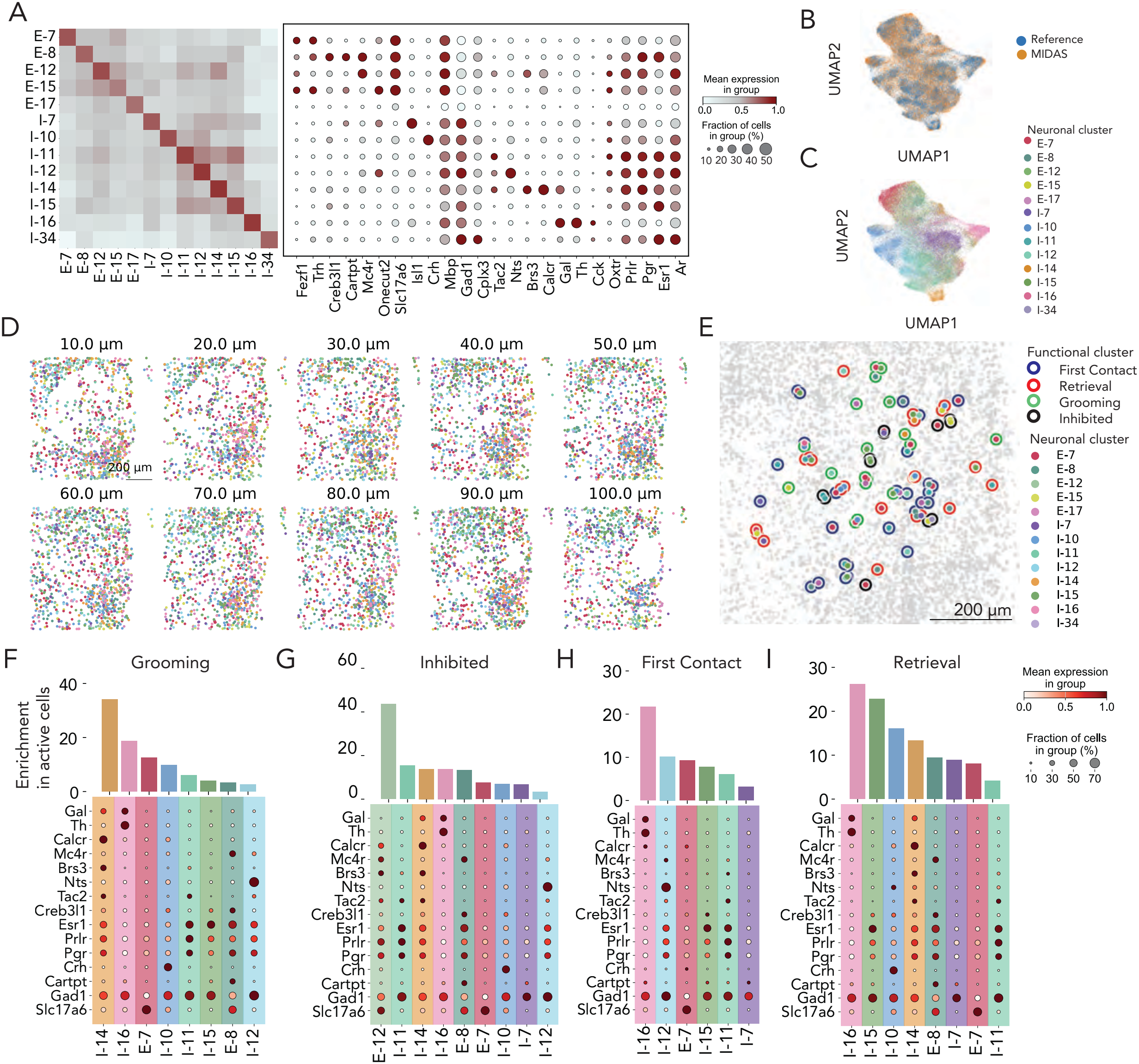
Each functional ensemble is enriched in distinct cell types with characteristic molecular and signaling signatures. **(A)** Left, heatmap showing the correlation between the mean expression profiles of neuronal clusters in the reference dataset (columns) and the MIDAS dataset (rows). The color bar indicates Pearson’s correlation coefficient. Right, dot plot showing the expression of marker genes across 13 relevant neuronal clusters. Dot size indicates the fraction of cells in each cluster expressing the corresponding gene, and color indicates the gene’s mean expression across clusters. **(B, C)** UMAP visualization of neurons from the MIDAS and reference datasets in a shared Harmony-corrected embedding, colored by dataset (B) or neuronal cluster identity (C). **(D)** Spatial distribution of neuronal clusters in a representative sample, shown in consecutive 10-µm-thick intervals along the *z*-axis. Each image displays the cells within one 10-µm-thick slab, together spanning the full 100-µm section. The circle marks the imprint of the GRIN lens. Scale bar, 200 µm. **(E)** Spatial distribution of registered neurons from sample shown in (D). The outer-ring color indicates functional ensemble membership, while the fill color indicates neuronal cluster identity. The remaining, unregistered cells are shown in gray. Functional ensembles are spatially intermingled throughout the tissue. **(F–I)** Neuronal-cluster composition of each functional ensemble: Grooming (F), Inhibited (G), First Contact (H), and Retrieval (I). Top, the contribution of each neuronal cluster to the enrichment of the corresponding functional ensemble, as described in the Methods. Bottom, expression of selected marker genes in the clusters. Gene expression was calculated across all cells within each cluster, rather than only the functionally annotated subset. Dot size indicates the fraction of cells in each cluster expressing the corresponding gene, and color indicates the gene’s mean expression across clusters; corresponding legends are shown on the right.

Neurons of matching cluster identity from the two datasets co-localized in a shared embedding (Fig. 5B, C). The clusters were spatially intermingled across the imaged region (Fig. 5D; Suppl. Fig. 5A) and present at broadly comparable frequencies, except I-34, which was approximately tenfold rarer (Suppl. Fig. 5B). The abundance of the clusters beneath and outside the GRIN-lens imprint matched (Suppl. Fig. 5C).

Each registered neuron was therefore jointly annotated with an *in vivo* functional ensemble and an *ex vivo* transcriptomic cluster identity, with no distinct spatial organization of functional ensembles within the molecularly intermixed neuronal population (Fig. 5E). We then asked how each of the four functional ensembles is represented in terms of transcriptomic clusters, presented below in the order of the highest to lowest cluster-specific enrichment.

### Molecularly defined neuronal subtype composition of the four activity ensembles

The Grooming ensemble was strongly enriched for *Gal*-positive neuronal populations, with *Gal*-expressing clusters (I-14 and I-16) accounting for 52% of the total enrichment (Wu et al., 2014; Kohl et al., 2018). Within Gal-positive populations, the strongest enrichment was observed for I-14 (34%), a *Gal*⁺/*Calcr*⁺/*Brs3*⁺ cluster that also expresses *Esr1*, *Prlr*, *Pgr*, and Androgen receptor (*Ar)*, suggesting broad sensitivity to reproductive and endocrine signals. I-16, a *Gal*⁺/*Th*⁺ cluster with comparatively much lower expression of these hormone receptors, showed the second-highest, though significantly lower, enrichment (18%; Fig. 5F). All other clusters showed enrichment values at least twofold lower than I-14. These findings closely align with the *FOS*–based activity mapping reported by Moffitt et al. 2018, which identified the I-14 cluster in both mothers, virgin females and fathers and the I-16 cluster in fathers as enriched among neurons activated during parenting behavior. The previously identified enrichment of I-16 in fathers only and not females, most likely stems from the differences in sensitivity between *Fos*- and Ca^2+^ dynamics-based measurements.

The Inhibited ensemble showed the clearest cluster-level enrichment pattern. Mc4r-positive clusters collectively accounted for 56% of the total enrichment. Among these, E-12, an excitatory Mc4r⁺/Calcr⁺/Brs3⁺ cluster, accounted for 43%, exceeding the enrichment of every other cluster by more than twofold, whereas E-8, a distinct Mc4r⁺/Cartpt⁺/Creb3l1⁺ excitatory cluster, showed only modest enrichment (13%; Fig. 5G).

The First Contact ensemble showed the strongest enrichment for the Gal⁺/Th⁺ cluster I-16 (21%), followed by the Nts⁺ cluster I-12 (10%) (Fig. 5H).

Finally, compared with the other activity populations, the Retrieval ensemble was molecularly heterogeneous, composed of several clusters in comparable proportions (Fig. 5I). Esr1-positive clusters accounted for approximately half of the enrichment, consistent with prior work showing Esr1 neurons to be preferentially active during retrieval (Fang et al. 2018). Among the top three enriched clusters representing this activity ensemble, I-16 (Gal⁺/Th⁺) contributed approximately 26%, I-15 contributed 22% but lacked a strong defining marker, and I-10 (Crh⁺/Oxtr⁺) contributed 16%. The distributed enrichment across clusters supports a view of Retrieval as a molecularly mixed, less distinctive relay rather than a function dominated by a single cell type. The enrichment of I-16 in both First Contact and Retrieval ensembles suggests that this cluster is recruited during both phases.

### Targeted imaging of molecularly defined populations

If the functional clusters can truly be identified by molecular markers, we would expect that expressing GCaMP specifically under the control of those marker genes would enrich for that specific functional cluster. Accordingly, we tested these assignments, by directly imaging individual candidate populations during mother parenting using genetically modified mouse lines marking these populations (Fig. 6A, B). The identification of I-14 neurons as the top candidate for the Grooming ensemble was validated by imaging this particular cell type during mother parenting (Fig. 6A, B) using an intersectional genetic strategy (Calcr::Cre x Gal::Flp mouse line) combined with a double conditional GCaMP-expressing virus (Fig. 6C–G; raw session traces in Suppl. Fig. 6). The mean activity of activated MPOA*^Gal^*^/*Calcr*^ neurons was similar to that of the Grooming ensemble profile (Fig. 6E), and a classifier assigned 100% of sessions to the Grooming ensemble (Fig. 6F). At the single-neuron level the population was more mixed but the largest proportion (40.8%) belonged to the Grooming ensemble (Fig. 6G).

**Figure 6.**
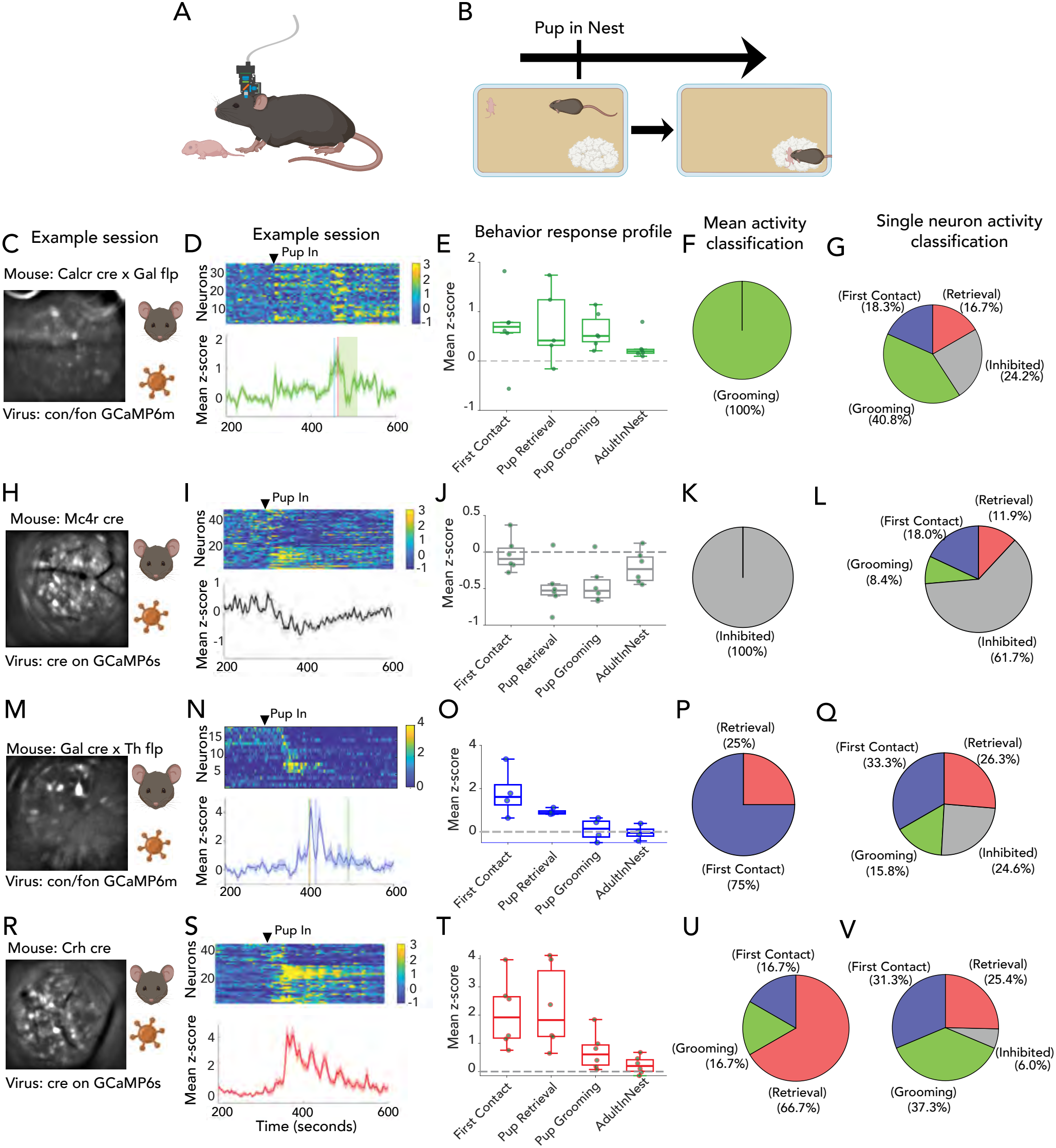
Targeted recordings of molecularly defined populations validate the ensemble assignments. **(A)** Microendoscopy imaging in a freely behaving mouse from genetically labeled cells. **(B)** Assay used for the cell type targeted recordings: a pup is introduced away from the nest and the session continues for 15 minutes post introduction. **(C–G)** *Gal*/*Calcr* neurons, recorded in Calcr-Cre × Gal-Flp mice with a Cre- and Flp-dependent (Con/Fon) GCaMP virus. (C) Example field of view. (D) Activity of all recorded neurons from a representative session (top) and their mean (bottom); shading, SEM; colored bars, behavior bouts. (E) Behavior profile of the recorded population; each point is one session. (F) Session-level classification of the population activity against the four ensemble profiles. (G) Classification of individual neurons. **(H–L)** *Mc4r* neurons, recorded in Mc4r-Cre mice with a Cre-dependent GCaMP6s virus; panels as in (C–G). **(M–Q)** *Gal*/*Th* neurons, recorded in Gal-Cre × Th-Flp mice with a Con/Fon GCaMP virus; panels as in (C–G). **(R–V)** *Crh* neurons, recorded in Crh-Cre mice with a Cre-dependent GCaMP6s virus; panels as in (C–G).

Targeted calcium imaging using an Mc4r-Cre line (Fig. 6H-L) provided functional support for the association between Mc4r-expressing neurons and the Inhibited ensemble: their population-level activity was classified as Inhibited in 100% of runs (Fig. 6K) and 61.7% of recorded neurons exhibited the Inhibited response profile (Fig. 6L). Because the Mc4r-Cre line labels both E-12 and E-8 transcriptional clusters, these recordings alone cannot independently resolve which cluster generated this activity; however the enrichment results suggest that the majority of this functional population may be composed of E-12 cells. A recent study assigned Mc4r neurons that are suppressed during social interaction following a period of acute social isolation primarily to the E-8 cluster, suggesting that Mc4r-positive populations may exhibit similar suppression dynamics across different social contexts (Liu et al 2025). We also observed a smaller portion (38.3%) of neurons exhibiting an increase in activity, most likely because the Mc4r-Cre line labels other clusters to a smaller extent (Fig. 5A),

We aimed to validate the First Contact assignment by imaging MPOA*^Gal^*^/*Th*^ neurons with a *Gal*-Cre × *Th*-Flp intersectional strategy and found that the average activity of these neurons peaked at first contact and matched the First Contact profile (Fig. 6M–Q). The average activity was classified as First Contact in 75% of trials and as Retrieval in the remaining 25% (Fig. 6P). The split may reflect a genuine functional heterogeneity within the *Gal*/*Th* population, consistent with the enrichment of I-16 in both ensembles as shown by MIDAS (Fig. 5H, I). At the individual-cell level, these neurons were heterogeneous: 33.3% displayed a First Contact–aligned activity pattern (Fig. 6Q), with a mean z-scored response approximately twice that of the next most responsive subgroup, thereby driving the population-level peak (Fig. 6O). The same single-cell analysis supported the prominent I-16 contribution to Retrieval and Inhibited in which 26.3% and 24.6% of individual neurons were classified as part of these ensembles, respectively (Fig. 6Q). This finding indicates functional heterogeneity within I-16 and its recruitment during multiple phases, although we cannot rule out the close temporal proximity of activity classifications between First Contact and Retrieval as well as the *Gal/Th*-Cre line labeling other molecular clusters including E-12 and E-8 to a smaller extent, as potential contributors to the observed heterogeneity.

Because I-16 had already been examined through intersectional *Gal*/*Th* imaging and I-15 lacked a strong defining marker, we next imaged *Crh* neurons using *Crh*-Cre mice, which marks I-10 but gave a less selective match than the other lines: the mean activity was classified as Retrieval in about two-thirds of runs, with the remainder split between Grooming and First Contact ensembles (Fig. 6R–V). Individual neurons were more functionally heterogeneous; 37.3% were classified as Grooming, 31.3% as First Contact, and only 25.4% as Retrieval (Fig. 6V). These observations are consistent with MIDAS results, showing the presence of the *Crh*-expressing I-10 cluster as one of the molecular clusters enriched in the Retrieval ensemble, but also exhibiting enrichment in other behaviors.

### Molecular logic of the parenting behavioral sequence

Transcriptomic profiling of functionally identified neurons revealed broad molecular differences among the four functional ensembles, spanning receptors and neuropeptides, biosynthetic and synaptic-release machinery, and transcriptional regulators. In addition to genes previously associated with parenting behavior (Suppl. Fig. 7A) we also identified genes most strongly associated with each ensemble in the following three steps. We first identified genes differentially expressed in each molecular cluster. We then weighted each gene’s expression difference by how strongly its cluster was enriched in a given ensemble. Finally, we ranked the genes by the resulting score (Methods). We refer to the highest-ranking genes as ensemble-associated markers, meaning a strong relative association with a functional ensemble rather than exclusive expression or a demonstrated role in the corresponding behavior (Fig. 7A).

**Figure 7.**
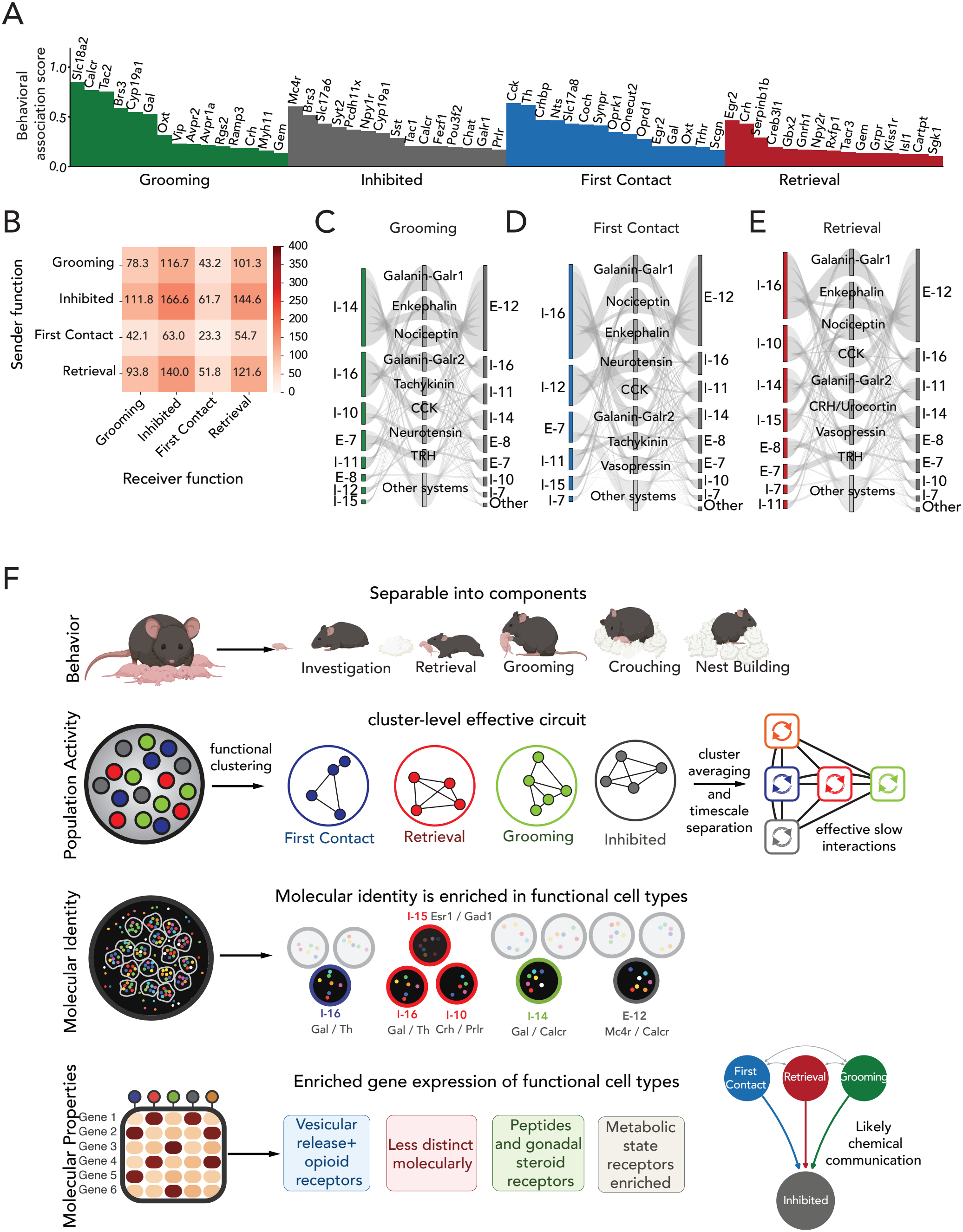
Molecular signatures and predicted signaling define a behavior-gated parenting sequence. **(A)** Top 15 genes associated with each functional ensemble. Positive marker genes were identified with a Wilcoxon rank-sum test and ranked using marker strength weighted according to the enrichment of the neuronal clusters in which they were detected. This approach combines marker genes from associated neuronal clusters to generate a composite molecular profile for each functional ensemble, as described in the Methods. **(B)** Predicted communication scores between functional ensembles, summed across signaling systems. Rows indicate the sending ensemble, and columns indicate the receiving ensemble. Scores were calculated using only ligand–receptor pairs included in the MERFISH gene panel, as described in the Methods. **(C–E)** Decomposition of the predicted communication directed to the Inhibited ensemble from Grooming (C), First Contact (D), and Retrieval (E). Left, contributing sender clusters; middle, signaling systems; right, receiving clusters. Communication scores were calculated from positive, cluster-level z-scored expression of measured sender and receiver genes, using only signaling systems (ligand–receptor pairs) included in the MERFISH panel. Cluster-level scores were combined into functional-ensemble scores considering neuronal-cluster enrichment and spatial proximity measured by MERFISH. Each ribbon represents the contribution of an individual signaling system and its associated sender–receiver molecular-cluster pairs; ribbon width is proportional to its contribution to the spatially weighted communication score. Lower-contribution signaling systems are grouped as “Other systems.” **(F)** Summary of findings. **Behavior.** Caregiving separates into discrete components: pup investigation, pup grooming, pup retrieval, crouching and nest building. **Population activity.** Functional clustering of MPOA neurons yields four ensembles — First Contact, Retrieval, Grooming and Inhibited — whose neurons are co-active rather than time-tiling. Averaging within clusters and separating timescales gives a cluster-level effective circuit with slow interactions between ensembles. **Molecular identity.** Each ensemble is enriched in distinct transcriptomic clusters: I-16 (*Gal*/*Th*) for First Contact; I-16, I-10 (*Crh*/*Prlr*) and I-15 (*Esr1*/*Gad1*) for Retrieval; I-14 (*Gal*/*Calcr*) for Grooming; and E-12 (*Mc4r*/*Calcr*) for Inhibited. **Molecular properties.** The ensembles differ in the receptor and peptide classes they express: vesicular release machinery and opioid receptors for First Contact, no distinctive set for Retrieval, peptides and gonadal steroid receptors for Grooming, and metabolic state receptors for Inhibited. Right, the three parenting ensembles are predicted to converge on the Inhibited ensemble through neuropeptide signaling.

Clear molecular distinctions emerged between these ensembles. The Grooming ensemble was enriched in several receptors: Calcitonin receptor (*Calcr)*, bombesin receptor subtype 3 *(Brs3)*, and arginine vasopressin receptor 1A *(Avpr1a)* as well as the neuropeptide galanin (*Gal)*, tachykinin 2 (*Tac2*), the vesicular monoamine transporter *Slc18a2 (VMAT2)*, and the steroid-biosynthetic enzyme cytochrome P450 family 19 subfamily A member 1 (*Cyp19a1)*. The Inhibited ensemble had enriched expression of receptors melanocortin 4 receptor (*Mc4r)*, bombesin receptor subtype 3 *(Brs3)*, and neuropeptide Y receptor Y1 *(Npy1r)* together with the synaptic-release genes Synaptotagmin-2 *(Syt2)* and the vesicular glutamate transporter *Slc17a6 (Vglut2)*. First Contact cluster featured the catecholamine-biosynthetic enzyme tyrosine hydroxylase (*Th)*, the neuropeptides cholecystokinin *(Cck)* and neurotensin *(Nts)*, the release-associated gene synaptoporin *(Synpr)*, and the opioid receptors *Oprd1* and *Oprk1*. Retrieval-associated genes had relatively weak enrichment. Its highest-ranking genes, including early growth response 2 (*Egr2)*, corticotropin-releasing hormone *(Crh)*, and protease inhibitor *Serpinb1b*, were only modestly more highly expressed in the molecular clusters contributing to this ensemble than in those contributing to the others (Fig. 7A). These marker sets provide a descriptive comparison of the molecular populations contributing to each functional ensemble.

The MERFISH panel included genes encoding secreted ligands, together with their release machinery, and receptors those ligands act on. This spatial transcriptomic information provided us with an opportunity to examine whether the ensembles are molecularly positioned to signal to one another, and in which direction. We treat this as an exploratory analysis: it uses co-expression of ligand–receptor pairs to predict which ensembles are molecularly positioned to communicate, producing a hypothesis about circuit architecture rather than a statistically tested claim, and the resulting network is a prediction to be validated by direct connectivity measurements. Expression of cognate ligand–receptor pairs across cell types has similarly been used to predict rich peptidergic signaling networks in cortex and in C. elegans, that are far denser than the associated synaptic networks (Smith et al., 2019; Ripoll-Sánchez et al., 2023). Following this approach, we computed a communication score for each ordered pair of ensembles and each signaling system: expression of the ligand and associated genes gave a sender score, expression of the corresponding receptors gave a receiver score, and the two were combined multiplicatively. Cluster scores were then aggregated into ensemble-level scores according to each cluster’s enrichment in that ensemble and weighted by the spatial proximity of the cells involved (Methods). The result is a relative, expression-based prediction of which ensembles could signal to which.

Interestingly, for every sender, the highest score was directed toward the Inhibited ensemble, giving this ensemble the largest cumulative incoming score (Fig. 7B) and the ordering of receivers was the same for all four senders, consistent with a shared dominant pathway rather than sender-specific targeting. The Inhibited ensemble nevertheless retained substantial outgoing score, suggesting a relative receiving bias rather than an exclusively unidirectional sink.

We next decomposed the predicted communication from each of the three parenting-related ensembles to the Inhibited ensemble into its contributing sender clusters, signaling systems, and receiver clusters (Fig. 7C–E, Suppl. Fig. 7B). There is no null model for the absence of a link, so a high score indicates a molecularly plausible channel rather than a statistically supported connection. I-14 and I-16 contributed most strongly to the predicted signaling from the Grooming to the Inhibited ensemble, whereas I-16 was the primary contributor from First Contact and Retrieval. E-12 was the principal recipient of signals from all three parenting ensembles. These values reflect the relative contribution of each enriched cluster in the functional ensembles to the predicted communication based on gene expression, and spatial proximity. Although these contributions are constrained by relative cluster enrichment within each ensemble, they also depend on ligand and receptor expression in the sending and receiving clusters and their spatial proximity, rather than being determined by enrichment alone.

Galanin–Galr1, representing the canonically inhibitory branch of galanin signaling, was the strongest predicted pathway from each parenting (Grooming, First contact, and Retrieval) to the Inhibited ensemble and consistently exceeded the predominantly excitatory galanin–GALR2 pathway. Enkephalin and Nociceptin are also consistently among the strongest predict pathways in these communications. Additional predicted pathways differed across ensembles. The Grooming ensemble contributed galanin–GALR2, CCK, Neurotensin and TRH pathways; First Contact contributed neurotensin, CCK, galanin–GALR2, Tachykinin and Vasopressin signaling; and the Retrieval ensemble contributed CCK, galanin–GALR2, CRH/Urocortin, Vasopressin and TRH signaling signaling (Fig. 7C–E). Thus, the three parenting ensembles shared a predominantly inhibitory galanin input to the Inhibited ensemble, accompanied by distinct secondary signaling pathways.

Together, these analyses connect the molecular composition of functionally identified neurons with candidate signaling relationships among the four ensembles. They predict convergence of several signaling systems onto the neuronal clusters contributing to the Inhibited ensemble, while identifying potential ensemble-specific pathways that may mediate this convergence. Determining the specific contributions of these pathways will require further functional perturbations.

## DISCUSSION

By combining MIDAS — single-cell multimodal imaging of in vivo activity and ex vivo spatial transcriptomics — with quantitative behavioral tracking, we linked the temporal structure of mouse caregiving to the dynamics of MPOA neuronal populations and to the molecular identity of the underlying cell types. Four key insights emerged from this study. We demonstrate that parenting is built from a reproducible sequence of discrete actions, sparsely represented in the MPOA by neurons that are each primarily tuned to one behavior. We also show that this activity resolves into four functional ensembles that become active in a fixed order, each anticipating the caregiving action it accompanies. Based on the transcriptomics profiles of the activity-recorded neurons, we found that three of the four ensembles are dominated by a distinct molecular cell type and the fourth is more heterogeneous. Finally, the activation sequence is not autonomous: it is initiated by pup-specific sensory cues and gated by the caregiving actions themselves. Together these findings bridge two complementary views of the MPOA, as a set of distinct circuit modules and as a collection of molecularly defined cell types, by showing that each cell type is recruited at a different moment of the caregiving sequence.

### MIDAS as a generalizable platform

Linking a neuron’s dynamics to its molecular identity has typically relied on the expression of immediate-early genes (IEGs) such as *FOS*. IEGs report cumulative activity above an induction threshold and therefore cannot distinguish ensembles defined by their temporal dynamics. Moreover, they cannot report suppression, leaving invisible an ensemble such as Inhibited, defined by a sustained fall below baseline.

Multimodal approaches that pair *in vivo* activity with *ex vivo* molecular identification of the same neurons overcome this limitation (Xu et al. 2020; Bugeon et al. 2022; Condylis et al. 2022; Prankerd, Shinn et al. 2026), and concurrent work has begun to extend such registration toward deeper structures and freely behaving animals (TRU-FACT; Wang et al. 2026; Yong et al. 2026). Most of these approaches, however, rely on two-photon imaging and in several cases on injected barcodes or specialized tissue handling. MIDAS instead registers the same neurons across *in vivo* one-photon imaging and *ex vivo* 3D MERFISH using only the local microvasculature and nuclear architecture as endogenous fiducials, substantially simplifying the imaging instrumentation and transgenic animal requirements. Because it depends only on intrinsic anatomical landmarks, the approach should generalize to other deep regions, to two-photon imaging, and to other behaviors and internal states.

### A sparse, state-encoding population

The MPOA’s activity during caregiving is sparse: roughly a third of recorded neurons were tuned to any behavior, and most of those to a single behavior, with the note that untuned here specifically means untuned to the six behaviors we scored. With that caveat, the MPOA looks closer to a labeled line, where distinct neuronal populations encode specific behaviors, than to the mixed selectivity of neighboring hypothalamic nuclei, such as VMHvl where most *Esr1* neurons are broadly selective and few are tuned to attack despite the requirement of this population for aggression (Remedios et al. 2017; Nair et al. 2023; Yamaguchi et al 2026). Within the MPOA, brief parenting actions and sustained states tended to be encoded with opposite sign: tuning to investigation, retrieval and pup grooming was predominantly activation, whereas tuning to time in the nest was predominantly inhibition. Sign and timescale went together — the suppression accompanying the in-nest states developed and persisted over minutes, far longer than the transient responses to the brief actions — so what behavior is underway may be signaled not only by which neurons are active but also by whether they are driven or suppressed, and for how long.

Two features argue that these ensembles encode a preparatory, persistent parental state rather than a moment-to-moment sensory or motor signal. First, ensemble activation preceded the corresponding behavior by tens of seconds and was anchored to pup introduction, mirroring the pre-behavioral activity ramps reported for MPOA and MPOA^Esr1^ neurons before pup retrieval and mounting (Wei et al. 2018; Fang et al. 2018). Second, activity persisted after actions ended, for a period longer than that predicted from the calcium indicator decay time constant, although the degree of persistence was similar across behaviors. It is clearest at the level of the ensembles: the Inhibited ensemble’s suppression has a full width of 153 s against a median transient width of 11 s, more than an order of magnitude beyond the timescale of the measurement. Such persistence is a hallmark of hypothalamic states encoding defensive (Kennedy et al. 2020), aggressive (Nair et al. 2023) and female mating; and affective states (Liu et al. 2024; Vinograd et al. 2024) are maintained by persistent dynamics that outlast their triggering stimuli and are gated by internal state (Anderson 2016). The antagonistic regulation of parenting and stress within the MPOA (Zhang et al. 2021) suggests that the Inhibited ensemble, in particular, may represent a competing-state dimension, actively suppressing alternative programs to stabilize the parental state, rather than a merely quiescent pool. These ensembles also act as units rather than as segments of a trajectory: within each ensemble, neurons were co-active rather than tiling time in a fixed order, so the temporal structure of caregiving is carried by transitions between a few co-active groups rather than by a sequence within them.

### Each parenting cell type is active at a different stage of caregiving

Assigning molecular identities to activity ensembles reframes a literature in which different MPOA cell types have been suggested as candidates for parenting control, showing instead that various cell types are recruited at successive moments of a single caregiving episode. *Gal*/*Th* neurons are active when the mother first contacts the pup, and *Gal*/*Calcr* neurons are active through sustained caregiving forming the two branches of the galanin-expressing population long implicated in caregiving (Wu et al. 2014; Kohl et al. 2018). *Esr1* neurons are active while the mother retrieves the pup whereas *Mc4r*/*Calcr* neurons are suppressed thereafter. *Calcr* literature is a case in point: *Calcr* marks two distinct MPOA types, the GABAergic *Gal*/*Calcr* parental neurons (I-14, our Grooming hub) and a glutamatergic *Mc4r*/*Calcr* type (E-12, our Inhibited hub). Prior work on *Calcr* and parenting implicates the former (Yoshihara et al. 2021) consistent with our assignment and confirmed by our *Calcr* × *Gal* recordings.

Beyond identity, the ensembles’ expression profiles indicate what each ensemble is tuned by, and how each might act. First Contact, engaged by adult females and males as well as pups, marking it as a general social-contact ensemble, carries tyrosine hydroxylase and opioid machinery. Its *Gal*/*Th* (I-16) identity is consistent with the galanin-expressing MPOA population whose projection to VTA drives social approach (Kohl et al. 2018). Its expression of opioid receptors connects it to a system that sets social valence, with μ-opioid signaling promoting social reward and κ-opioid signaling driving aversion (Le Merrer et al. 2009; Lutz & Kieffer 2013). This collective structure gates the onset and motivation of maternal care, shifting the balance between pup approach and rejection (Bridges & Grimm 1982; Klein et al. 2014; Swain et al 2019). δ- and κ-receptor transcripts are both present in the MPOA at lower abundance than the μ-receptor that dominates bulk binding (Mansour et al. 1994; DePaoli et al. 1994), so this enrichment likely reflects a cell-type-specific signal resolved by single-cell profiling within a μ-dominated region.

The reproductive-hormone receptors, which are broadly expressed across MPOA neurons, are concentrated in the Grooming ensemble. Their convergence on the sustained, caregiving-aligned ensemble gives activity-based support to the view that the MPOA reads reproductive state into parental action (Numan & Insel 2003; Bridges 2015) and links it to hormone-defined parental populations characterized previously (Fang et al. 2018; Yoshihara et al. 2021; Brown et al. 2017). This is especially informative given evidence that hormonal signaling not only activates but configures preoptic parenting neurons. For example, androgen-receptor signaling in a preoptic parenting population reshapes its intrinsic properties to bias behavior toward pup-directed aggression (Logeman et al. 2025). The convergence of androgen receptor (*Ar)* with estrogen receptor 1 *(Esr1)*, progesterone receptor *(Pgr)* and prolactin receptor *(Prlr)* on I-14 suggests it may be such a hormonally configured node, one whose output is tuned rather than fixed, offering a molecular reading of how a single ensemble could support the state- and sex-dependent flexibility of parental behavior.

More speculatively, these profiles suggest how the ensembles might be molecularly coupled. Our analysis on relative expression of receptor-ligand pairs suggests that the three parenting ensembles behave as net senders converging on the Inhibited ensemble, with several distinct ligand systems directed onto the same target. The strongest predicted pathway from each parenting to the Inhibited ensemble is galanin–GALR1, the canonically inhibitory branch of galanin signaling, which exceeded the excitatory galanin–GALR2 pathway and other pathways independent of the sender. An inhibitory trio driving one excitatory target is a switch in network polarity. The role of the Inhibited ensemble as a convergent receiver, resembles the hub organization described for peptidergic networks in other systems (Ripoll-Sánchez et al. 2023; De La Cruz Rothenfusser et al. 2026). Its strong expression of *Mc4r*/*Calcr* allows it to act as a melanocortin- and state-sensing receiver, consistent with the observed dynamics, since co-released fast transmitters and neuropeptides act across qualitatively different timescales (Nusbaum et al. 2017) with fast synaptic transmission carrying the ordered second-scale transitions, slow peptidergic signaling the sustained components.

### A sensory- and behavior-gated cascade

Behavior perturbation showed that the activation sequence is not a self-running chain. Restricting motor execution left the First Contact entry point largely intact but sharply reduced forward drive into the downstream ensembles, and adult conspecific cues that engaged First Contact failed to recruit them, indicating that an engaged First Contact is necessary but not sufficient for subsequent parenting activities. The neural sequence is also less tightly ordered than the accompanying behavioral sequence (Kendall’s W = 0.574 against 0.784), as expected from a behavior-dependent progression rather than an autonomous one. This view is supported by the reduced activity of the downstream ensembles upon motor restriction without silencing them, so they begin to engage when the pup is present even if the action cannot be completed; and pup urine on the blob, the most effective reduced cue, activated the Retrieval and Grooming ensembles, whereas adult cues did not. However, this cue was also retrieved to the nest, so the sensory and behavioral contributions cannot be separated by that comparison alone. Pup-specific sensory information is therefore sufficient to initiate the downstream ensembles but not to drive them fully, which additionally requires the pup-directed behavior itself.

These findings are reminiscent of the classical ethological account in which instinctive behavior progresses not as an internal program but as a chain in which each act exposes the animal to the releaser for the next (Craig 1918; Tinbergen 1951), and they fit the dependence of parental behavior on pup-derived olfactory, somatosensory and auditory cues (Wu et al. 2014; Marlin et al. 2015; McRae et al 2023). Our reduced-cue stimuli follow the strategy used to dissect infant-directed aggression in males (Isogai et al. 2018), though the cues that engage the parenting ensembles are a largely orthogonal set. More broadly, this places the cascade within the view of the hypothalamus as a structure that gates sensory-to-motor transformation according to context rather than issuing fixed motor commands (Anderson 2016; Lin et al. 2011; Karigo et al. 2021; Chen & Hong 2018). It complements the projection-module account of MPOA parenting circuitry (Kohl et al. 2018): rather than each module independently driving its own component of care, the ensembles are engaged in a fixed order whose progression depends on pup cues and the actions they evoke. A recently reported MPOA circuit that releases mounting only when internal drive coincides with social touch offers a precedent for such conjunctive gating (Salay et al. 2025). Our data place the parenting circuit toward the behavior-dependent rather than the behavior-driven end of this spectrum: pup cues initiate the downstream ensembles, but behavioral execution is required to facilitate, rather than absolutely allow, their full progression.

### Limitations

We recorded the activity of each ensemble but not the connections between them, so inter-ensemble interactions are not uniquely identifiable. Finally, most recordings were made in mothers, whereas fathers, experienced virgins and animals at different reproductive stages differ precisely in the hormone-receptor populations prominent in the Grooming ensemble; whether these states tune a shared circuit or substitute a different one must be tested.

### Outlook

The activity dynamics of a given ensemble predict the contribution of each ensemble in executing parenting behavior. The molecular identity of a given ensemble provides tools to genetically test those predictions, since each ensemble maps onto one or few cell types that are accessible with existing driver lines. Silencing MPOA^Gal/Th^ should preferentially impair entry into the sequence, silencing MPOA^Gal/Calcr^ should impair sustained caregiving, and manipulating MPOA^Mc4r/Vglut2^ should alter bout termination; targeted manipulation of the predicted ligand–receptor pairs would test the inferred communication network. The receptors that distinguish the ensembles should also provide access to internal state in a cell type specific manner: androgen receptor (*Ar)*, estrogen receptor 1 *(Esr1)*, progesterone receptor *(Pgr)* and prolactin receptor *(Prlr)* on MPOA^Gal/Calcr^, and melanocortin 4 receptor *(Mc4r)* and neuropeptide Y receptor Y1 *(Npy1r)* on the Inhibited ensemble, are candidate entry points for asking how hormonal and metabolic state tune the sequence. The four response types that lacked a reproducible behavioral correlate are further targets, since MIDAS assigns molecular identities to neurons regardless of whether their activity aligns with a scored behavior. Separating the behavior-gated from the behavior-driven model will require decoupling sensory drive from motor execution, such as supplying the pup-derived drive that normally engages a downstream ensemble while preventing the matching action and asking whether the ensemble reaches full activation on drive alone. Extending MIDAS to such perturbations, and to other regions and behaviors, should let the same framework of behavioral structure, population dynamics and molecular identity be applied wherever activity and transcriptome can be imaged in the same tissue.

In sum, the MPOA represents parenting as a sensory- and behavior-gated sequence of four molecularly distinct functional ensembles, each active at a different stage of caregiving (Fig. 7). This ties the temporal structure of caregiving to the dynamics and molecular identity of the neurons that produce it.

## Acknowledgments

We thank S. Sullivan for assistance with mouse husbandry, manual behavior scoring and genotyping; K. Clausing, V. Kapoor, S. Jayakumar and M. Nair for help with experiments and analysis. Inscopix for technical support; members of the Dulac, Zhuang, and Murthy laboratories for helpful advice on experiments and analysis and comments on the manuscript. The work is funded by BBRF NARSAD Young Investigator award (grant number: 32414) to M.M.R., NIH (grant number: R01HD082131 to C.D.; grant number: R01NS116593 to V.M. X.Z. and C.D.). X.Z. and C.D. are investigators of the Howard Hughes Medical Institute.

## Author Contributions

M.M.R., D.C., X.Z. and C.D conceived and designed the study. M.M.R. and C.D conceived and designed the parenting study of the MPOA. M.M.R., D.C., M.T., X.Z., and C.D. conceived and designed MIDAS and the *in-vivo* to *ex-vivo* registration. M.M.R. performed the behavior and in vivo imaging experiments. D.C. designed the 3D MERFISH experiments and the cross-modality alignment of cells with MIDAS with input from X.Z. and performed 3D MERFISH experiments with help from R.F. and A.R.H. L.X. performed the automated quantification of behavior. M.M.R. and J.Z.V. conceptualized the clustering framework to analyze the in vivo imaging dataset. M.M.R. and D.C. performed all the data analysis. A.K. wrote the computational pipeline to register cells across in vivo and ex vivo images. V.M. provided critical inputs in designing MIDAS and formalizing the analysis of the calcium imaging dataset. M.M.R., D.C. X.Z. and C.D. interpreted the data and wrote the manuscript with input from all authors.

## MATERIALS & METHODS

### Animals

Mice were maintained on a 12 h:12 h light–dark cycle with access to food and water ad libitum. The temperature was maintained at 22 °C and humidity between 30% and 70%. All experiments were performed in accordance with National Institutes of Health guidelines and approved by the Harvard University Institutional Animal Care and Use Committee. Experiments were conducted in adult mice (2–6 months of age). For parenting experiments, adult male and female mice were mated and co-housed; upon birth of the pups, the adults were separated and moved into a new cage, where they were housed for a minimum of 2 days before behavioral assays. For virgin females, adults were transferred to a new cage and housed for 2 days before being subjected to parenting assays. Pups used in parenting assays were P1–P4.

The following mouse lines were obtained from The Jackson Laboratory: C57BL/6J (000664), Mc4r-2a-Cre (030759), Crh-Cre (012704). And these were obtained from Mutant Mouse Resource & Research Centers Gal-Cre (MMRRC, 36969) and Th-Flp (MMRRC_050618-MU). Calcr-IRES-Cre mice were generated by the Gene Targeting and Transgenics Center at the Janelia Research Campus using accession number NM_001042725.1. The Gal-Flp line was generated by CRISPR/Cas9-mediated knock-in of a P2A-FlpO cassette 3’ of the STOP codon (Exon 6) of the galanin gene (Biocytogen). Sample sizes were chosen on the basis of common practices in animal behavior experiments and power analyses based on effect size.

### Behavioral assays

All behavioral experiments were performed during the animals’ dark cycle in a room illuminated by infrared or red light. Mice were habituated in the experimental room for 10–20 min before testing. All assays were conducted in the subjects’ home cages, and behavior was recorded with a top-mounted camera.

#### Parenting assay

Mice were placed in their home cage with the nest intact and recorded for 5 min without any stimulus to obtain a baseline. One C57BL/6J pup (P1–P4) was then introduced into the corner farthest from the nest, and the adult was allowed to interact with it for 15 min. The pup was removed and recording continued for a further 5 min, giving a total session duration of 25 min.

#### Preparation of pup-derived stimuli

The blob was cast from silicone (Body Double, Smooth-On) and shaped to the dimensions of a P4 pup. Pup urine (∼200 µl) was collected from an isolated P4 pup into an Eppendorf tube and applied to the blob with a paintbrush immediately before presentation. Pup ultrasonic vocalizations were recorded from P4 pups isolated from the mother in a clean cage using a CM16/CMPA condenser microphone (Avisoft Bioacoustics). A 1 min recording was looped continuously for the 15 min presentation and played through an AT100 speaker (Binary Acoustic Technology) at approximately 80 dB, positioned at the side of the cage away from the nest. The inert object control was a fresh 1.0 ml Eppendorf tube.

#### Stimulus panel — behavioral assay

To test which pup-derived cues are sufficient to elicit retrieval, each stimulus was presented in the home cage and scored for whether it was carried to the nest. Stimuli were the pup (n = 34), the blob alone (n = 17), the blob with pup calls (n = 16), the blob with pup urine (n = 16), the inert object alone (n = 12), the object with pup calls (n = 10), and the object with pup urine (n = 10).

#### Stimulus panel — imaging assay

For imaging, animals were placed in the home cage with a nest and recorded for a 5 min baseline. A single test stimulus was then introduced and the animal allowed to interact with it for 15 min. The stimulus was removed, and a pup (P1–P4) was introduced into the corner farthest from the nest as a within-session reference for classifying the recorded clusters. The adult was allowed to interact with the pup for 15 min before the assay and recording were terminated. Test stimuli were food, the blob alone, the blob with pup calls, the blob with pup urine, an adult female, and an adult male; each animal received one stimulus presentation per session.

#### Motor-restricted (head-fixed) assay

For restricted parenting, animals were head-fixed on a platform by the titanium headplate implanted during lens surgery, following 5 min of habituation to head fixation. After a 5 min baseline, a pup was presented five times for 1 min each with an average inter-presentation interval of 2 min. The experimenter held the pup close enough for the animal to touch it with its nose and lick it, but the animal could not retrieve or otherwise manipulate it. The animal was then released into its home cage and recorded for a 3 min baseline before one pup was presented in a corner away from the nest; this unrestricted phase served as the within-session reference used to assign functional identities to the recorded clusters. The adult was allowed to interact with the pup for 15 min before the trial was terminated. All phases were recorded with a top-mounted camera.

### Behavior tracking and annotation

#### Pose tracking

Behavior was tracked with DeepLabCut (Mathis et al., 2018). Videos were used to track 14 body points on the adult, 4 body points on the pup, and 10 edge points delineating the nest (Suppl. Fig. 1A). Separate networks were trained for the adult, pup, and nest on approximately 1,000 labeled frames each, to a test accuracy of 3 px, and the corresponding coordinates were extracted for each frame. Spurious detections were corrected by extrapolation and by median filtering over a 3 s window. Nest edge points received additional processing: irregular nest contours were corrected using a convex hull–based filter to obtain a stable nest representation.

#### Geometric definition of behaviors

Using the corrected points, we quantified parenting behaviors involving adult–pup, adult–nest, pup–nest, and adult–pup–nest interactions. Geometric features were computed with the shapely.geometry library by constructing polygons for the adult mouse and nest, and a line object for the pup. Two ellipses were generated with the shapely.affinity library, one centered on the adult polygon and another on the pup line, to define interaction zones around the adult and pup. Nine parameters and their associated geometric features were used to quantify 12 distinct parenting behaviors. Of these, five were retained for analysis — in nest, investigation, retrieval, sitting with pup, and in nest with pup — because they were discrete, unambiguously defined by the geometry, and corresponded to behaviors that could also be scored manually.

#### Manual annotation

Behavior in the imaging sessions was annotated manually in real time by an observer blind to experimental condition. Bouts were scored at the shortest interval resolvable at playback speed, with no minimum-duration criterion applied. Behaviors were scored as overlapping rather than mutually exclusive categories, so that a frame could be assigned to more than one behavior; crouching with pup, for example, occurs within adult in nest. First contact was defined as the first five frames of any adult–pup interaction following pup introduction.

### Behavioral sequence analysis

For each session, behaviors were ordered by the time of their first occurrence relative to pup introduction. Concordance of this ordering across sessions was quantified with Kendall’s coefficient of concordance (*W*) and tested against a null distribution generated by 1000 random permutations of the ranks within each session. Behaviors that did not occur in a session — most often nest building — were treated as absent from that session, and *W* was computed over the sessions in which all included behaviors occurred.

Adult in nest was excluded from the concordance analysis: because the adult is in the nest throughout the pre-introduction baseline, its first occurrence necessarily precedes every other behavior, and including it inflates *W* without testing anything. Concordance is therefore reported over the five pup-directed behaviors, and over the four remaining behaviors in the subset of sessions in which nest building did not occur.

Pairwise precedence was computed as the proportion of sessions in which the first occurrence of one behavior preceded that of another, evaluated only in sessions where both occurred. Transition probabilities were computed as the probability of entering each behavior given the behavior currently underway, normalized over the destination behaviors for each starting behavior. For the transition probability analysis, Adult in the nest behavior as assigned only if the animal was not doing any other behavior at that instant.

Manual annotation was analyzed for all imaging sessions. The automated pipeline was analyzed identically but on a separate cohort, comprising the first parenting session of each mother, including animals whose lens placement missed the target; this cohort was included to sample behavior across a larger number of animals independently of imaging experiments.

### Stereotaxic surgery and GRIN lens implantation

Mice were anesthetized with isoflurane (5% for induction, 2% for maintenance) in oxygen and placed in a stereotaxic frame on a heating pad. Sustained-release buprenorphine (1 mg/kg, SC) was given at the start of surgery for post-operative analgesia. All surgeries were performed on a C57BL/6J background.

Virus was injected unilaterally into the medial preoptic nucleus at anterior-posterior 0.0, medial-lateral 0.3 and dorsal-ventral −4.8 mm relative to bregma (Paxinos and Franklin atlas). C57BL/6J mice received AAV-Syn-GCaMP6s-WPRE-SV40 for non-conditional expression (Addgene #100843; Chen et al., 2013); Mc4r-Cre and Crh-Cre mice received AAV-Syn-FLEX-GCaMP6s-WPRE-SV40 for Cre-dependent expression (Addgene #100845); and Calcr-Cre × Gal-Flp and Gal-Cre × Th-Flp mice received AAV-EF1a-Con/Fon-GCaMP6m for combined Cre- and Flp-dependent expression (INTRSECT 2.0; Fenno et al., 2020; Addgene #137119). Viruses were serotype AAV1 and AAV8 for the Con/Fon construct, packaged by Addgene, at titers of 2–8 × 10¹² vg/ml. In each case 400 nl was delivered over 20 pulses at 20 nl/s with a 15 s inter-pulse interval, and the needle was left in place for 10 min before slow retraction.

Fifteen minutes after virus injection, a 25-gauge blunt needle (SAI Infusion Technologies; VWR 89134-146) was lowered at 1 mm per 5 min to dorsal-ventral −4.7 mm to create a tract, then withdrawn slowly. An integrated GRIN lens and baseplate assembly (ProView Integrated Lens; Inscopix) was inserted into the tract at 1 mm per 10 min and seated 100 µm below the end of the needle tract, at dorsal-ventral −4.8 mm. No tissue was aspirated above the implant site. For the freely behaving parenting experiments we used a single-channel lens (0.6 × 7.3 mm); for the MIDAS experiments we used a dual-color lens (0.66 × 7.3 mm), which permits simultaneous imaging of GCaMP-expressing neurons and the vascular stain in the same field of view. The assembly was secured to the skull with dental cement (Parkell), and a titanium headplate was attached at its base with dental cement to permit head fixation as and when required. Because the lens and baseplate are integrated, no separate baseplating surgery was required.

Mice were housed individually for 1 week after surgery, then co-housed with one or two cagemates for a further 3–4 weeks to allow GCaMP expression and clearing of the imaging window. Lens placement was verified by post hoc histology, and only imaging data from correctly targeted lenses were analyzed.

### Microendoscopy calcium imaging

Calcium imaging used an nVista 2.0 miniature microscope (Inscopix) for the freely behaving parenting experiments. MIDAS experiments used an nVue 2.0 dual-color microscope (Inscopix) together with the dual-color lens, so that GCaMP-expressing neurons and the retro-orbitally injected vascular dye could be imaged in the same in vivo structural stack. Acquiring both channels through the same optical path places the recorded neurons within the vascular pattern that subsequently serves as the fiducial for registration to the ex vivo confocal volume. Images were acquired at 10 Hz, with LED power and exposure adjusted per animal so that the brightest calcium transients remained below saturation. Imaging ran continuously throughout each session; acquisition was started and stopped together with the behavior camera by a TTL pulse from an Arduino microcontroller, so that neural and behavioral recordings were synchronized from the first frame.

To measure neuronal activity at single-cell resolution in the MPOA, we performed microendoscopic calcium imaging in C57BL/6J, Gal-Cre × Calcr-Flp (n = 3), Gal-Cre × Th-Flp (n = 2), Crh-Cre (n = 3), and Mc4r-Cre (n = 3) mice. The main functional dataset analyzed in Figures 1–3 comprised 2,496 neurons recorded across 19 sessions from 7 C57BL/6J mice. A further 7 C57BL/6J mice were used for the MIDAS experiments in Figures 4 and 5. Sessions were treated as independent observations, since recordings were made in naturalistic home-cage conditions without training, behavior in one session does not depend on preceding sessions, and fields of view differ across sessions such that largely non-overlapping populations of neurons are sampled. All imaging experiments were conducted during the animals’ dark cycle in the home cage, which was placed in a noise-isolation chamber and illuminated with infrared light.

#### Calcium imaging preprocessing and cell extraction

Images were processed in two steps. First, raw data were imported in the proprietary Inscopix format into the Inscopix Data Processing Software (IDPS v1.8.0.3519), spatially downsampled by a factor of four to reduce file size without loss of resolution, and spatially bandpass filtered between 0.005 and 0.5 cycles per pixel. Motion correction was performed in IDPS and the resulting images saved as TIFF stacks.

Second, calcium traces were extracted and deconvolved with the CNMF-E pipeline (Zhou et al., 2018; https://github.com/zhoupc/CNMF_E) using the following parameters: patch_par = [2,2], gSig = 3, gSiz = 13, ring_radius = 9, min_corr = 0.8, min_pnr = 8, with foopsi deconvolution under an AR(1) model. The spatial and temporal components of every extracted unit were inspected manually for signal-to-noise ratio, peak-to-noise ratio, footprint size, motion artifacts and decay kinetics, and components deviating clearly from the population distribution were discarded. Units with elongated, thin footprints were removed using custom MATLAB code.

Traces were z-scored using the mean and standard deviation computed over the entire recording. The 5 min period preceding pup introduction was used as the baseline against which ensemble activation onsets were defined. Cells were not tracked across sessions; each session was analyzed as an independent population.

### Analysis of neural activity

#### Behavior tuning

A neuron was counted as tuned to a behavior if its mean activity across all bouts of that behavior differed from a null distribution constructed by circularly shifting the neuron’s trace by 1,000 independent random offsets while holding the bout structure fixed. Tuning was evaluated separately in each direction, giving positively and negatively tuned counts. *P* values were corrected for multiple comparisons across all neuron × behavior tests using the Benjamini–Hochberg procedure, and neurons with *q* < 0.05 were counted as tuned. All tuning percentages are expressed over the full set of 2,496 recorded neurons, except for nest building. Neurons from sessions in which a behavior did not occur cannot be tuned to it, and nest building was absent from the sessions contributing 1,852 of the 2,496 neurons, and its tuning prevalence is therefore reported over the 644 neurons recorded in the six sessions in which it occurred, which is the denominator for which it was measurable.

Confidence intervals for tuning proportions were computed as Wilson score intervals, which unlike the normal approximation remain within [0, 1] for proportions near zero such as crouching with pup (0.8%). Because neurons recorded in the same session share behavior timing and imaging conditions, the observed between-session variance in tuned fraction was compared with the binomial expectation for each behavior, and the effective sample size was divided by the resulting design effect before computing each interval. Intervals are therefore wider than the pooled binomial interval and should be read as covering both sampling and between-session variability.

Fold enrichment of co-tuning is reported with the interval on the conditional proportion divided by the marginal tuning frequency of the second behavior, which treats that marginal as fixed.

#### Co-tuning

For each ordered pair of behaviors, we computed the proportion of neurons tuned to the first that were also tuned to the second, and the fold enrichment of that overlap relative to the product of the two marginal tuning frequencies, which is the overlap expected if the two populations were independent. The number of doubly tuned neurons is reported alongside each value, since fold enrichment is unstable when the overlap is small.

#### Persistence index

For each neuron, the persistence index was defined as the ratio of mean activity in the 3–10 s following bout offset to mean activity during the bout, pooled across all qualifying bouts. A bout qualified if it lasted at least 0.5 s and if no further bout of the same behavior began within the post-offset window; overlap with a concurrent background state such as adult in nest was permitted, since these states run continuously and the ratio is interpreted accordingly. Because the index is a ratio, neurons whose during-bout mean lies near zero yield arbitrarily large values of either sign; rather than excluding them, all neurons with at least one qualifying bout were retained and values were clipped at |PI| = 1.5. Of 2,496 neurons, 551 fell on the clip and 748 had a during-bout mean below 0.25 in absolute value; both are reported because the clip conceals them. The reported median of 0.90 is computed over all scored neurons after clipping.

#### Transient kinetics

Calcium transients were detected as excursions above **2.0** SD of the baseline distribution. For each event we computed the full width at half maximum, the 10–90% rise time, and an exponential decay constant, and we summarized the population by the median of each. To ask whether persistence was behavior-specific, events were assigned to the behavior underway at the event peak, and the FWHM distribution for each behavior was compared with that of events occurring during frames with no behaviors labeled.

#### Functional clustering of neurons

Neurons were clustered by the shape of their activity using the raw extracted traces. Traces were smoothed with a 5 s moving average, z-scored across the entire recording, and the mean of the 300 s pre-introduction baseline subtracted from each neuron. k-means clustering (squared Euclidean distance) was applied to the baseline-subtracted traces over the 300 s following pup introduction, with k = 8 chosen by the elbow method on the within-cluster sum of squares.

Each session was clustered independently and without reference to the behavioral annotation, so cluster labels are arbitrary within a session and not comparable across sessions. Clusters were matched across sessions by their behavior profiles, defined as the mean z-scored activity of a cluster’s neurons during each annotated behavior. Four profiles recurred consistently across sessions and animals and were designated First Contact, Retrieval, Grooming and Inhibited; the remaining four clusters per session had no reproducible behavior profile and were excluded from downstream analyses. For the single-neuron examples in Suppl. Fig. 2E, each neuron’s z-scored trace was plotted for 5 neurons from each cluster along with the behavior ethogram of the session.

#### Separability of ensembles

Separability was assessed in behavior-profile space, a four-dimensional feature space comprising mean activity during first contact, retrieval, grooming and adult in nest. The silhouette coefficient was +0.357 (bootstrap 95% CI [+0.256, +0.494]) against a label-shuffled null with mean −0.126 (p = 0.001), and the embedding was visualized by t-SNE. PERMANOVA over the same space gave pseudo-F = 49.04 (p = 0.0002, 4,999 permutations), with Bonferroni-corrected pairwise comparisons between ensembles. Ensemble identity was predicted from the behavior profile by linear discriminant analysis with leave-one-session-out cross-validation, giving 81.6% accuracy (62 of 76; permutation p = 0.002) against a chance level of 25%. k-nearest-neighbor label consistency, the fraction of a neuron’s k nearest neighbors in profile space sharing its label, was computed at k = 1, 3 and 5 against a permuted-label null.

#### Assignment stability

Per-neuron assignment stability was estimated by bootstrap resampling of time frames (B = 300–500), recomputing cluster centroids on each resample and recording the proportion of resamples in which each neuron retained its assignment. Neurons with stability above 0.8 were counted as confidently assigned.

#### Classification of targeted recordings

Sessions from the driver lines were classified using an LDA model trained on the behavior profiles of the 19 sessions in the main dataset. Each session’s clusters were assigned to the four canonical labels under a strict one-to-one constraint using the Hungarian algorithm, so that exactly one cluster received each label and the remainder were designated Unclassified.

#### Ensembles in fathers and virgin females

Fathers (7 sessions from 3 animals), naive virgin females (6 from 3 animals) and experienced virgin females (n = 6 from 3) were recorded and preprocessed exactly as the mothers, and each session was clustered independently under the same parameters (k = 8 on the 300 s following pup introduction). Behavior profiles were computed as for the main dataset, as the mean z-scored activity of each cluster’s neurons during first contact, retrieval, pup grooming and adult in nest. Each cluster was then classified with the LDA trained on the 19 mother sessions. A call was accepted only if the cluster’s profile fell within the 95% confidence region of the assigned class, evaluated as the Mahalanobis distance to the class mean under the model’s pooled within-class covariance; where more than one cluster in a session was assigned the same ensemble, the cluster with the largest posterior margin was retained and the others left unassigned. An ensemble that met no accepted call in a session was recorded as not identified, so the number of sessions contributing to each ensemble differs and is given in the figure.

Separability of the ensemble partition in each session was quantified with the Calinski-Harabasz index, computed over the same 300 s post-introduction activity space used for clustering. Because the index scales with neuron count and dimensionality, it was expressed as a z-score against a within-session null: each neuron’s trace was circularly shifted by an independent random offset, the clustering repeated at k = 8, and the index recomputed, over 100 shuffles per session. The shift preserves each neuron’s autocorrelation, event rate and event amplitude while destroying alignment between neurons, so the null reflects the structure attainable from that recording in the absence of shared temporal organization. Experienced and naive virgin females were compared by two-sided Welch t-test on the session z-scores. One session was identified as an outlier by a two-sided Grubbs test (α = 0.10) applied within group and excluded from the test; it is shown in the figure.

#### Ensemble sequence and kinetics

The activation onset of each ensemble in each session was defined as the first crossing of 2 SD above the pre-pup baseline sustained for at least 5 frames (0.5 s). Ensembles were ranked by onset within each session, and concordance across sessions quantified with Kendall’s *W* against a permutation null as above. Pairwise precedence between ensembles was computed as for the behaviors. Neural onsets were compared with the first occurrence of the matching behavior in the same session, and the lead reported as the median difference across sessions.

Each ensemble’s mean kinetic profile was computed by pooling all cluster instances across sessions (n = 13–17 per labeled ensemble, 61 for Unclassified), each contributing one cluster’s session-mean activity z-scored to its pre-pup baseline. Profiles were characterized by rise time (10–90% of peak), rise slope, time to peak, decay time constant, half-decay time, sustainment index, full width at half maximum, symmetry (rise/decay ratio), peak amplitude, and skewness. Differences between ensembles were tested by Kruskal–Wallis.

#### Synchrony and sequence within an ensemble

For each cluster activation, individual neuron traces were smoothed over 30 frames and analyzed in a window from 10 s before to 60 s after the cluster onset, defined as the first crossing of 2 SD above a 250 s baseline sustained for at least 5 frames. Two indices were computed. The synchrony index was the mean pairwise zero-lag correlation between constituent neurons. The sequence index quantified the ridge-to-background contrast of the peak-sorted activity matrix: for each neuron, the ridge value is its activity at its own peak and the background its mean activity outside a window around that peak, and the index is the difference between the mean ridge and mean background divided by their sum, bounded in [−1, 1] and near zero for a co-active ensemble. Both indices were compared against 500 circular shuffles in which each neuron’s trace was independently rolled by a random offset, preserving its autocorrelation and amplitude distribution while destroying inter-neuronal alignment, and expressed as z-scores against that null. *P* values are one-sided, the fraction of shuffles equaling or exceeding the observed index. Activations were classified as synchronous if the synchrony *p* < 0.05 while the sequence *p* was not, sequential if the reverse, and asynchronous if neither.

### Retro-orbital dye injection and in vivo structural imaging

After the final behavioral session, animals were anesthetized with ketamine (100 mg/kg, IP) and head-fixed with the miniscope attached, so that the structural stack was acquired through the same optical path and in the same field of view as the functional recordings. Image acquisition was started before dye delivery, so that vessels were identified by their filling rather than from a static image. Fixable Texas Red dextran-lysine (3,000 MW; Thermo Fisher D1863) was then injected retro-orbitally, 100 µl at 25 mg/ml. A z-stack was acquired by dividing the full axial range of the nVue miniscope into four equally spaced planes, with ∼300 frames per plane, followed by a final ∼300-frame acquisition at the experimental imaging plane.

Immediately after the imaging session, animals were perfused with ice-cold 4% paraformaldehyde containing wheat germ agglutinin (Thermo Fisher W32464), prepared as a 5 mg/ml stock with 30 µl added per 20 ml of fixative.

### Processing tissue for MERFISH

After perfusion the head was left in 4% paraformaldehyde for 16 h before the lens was removed and the brain dissected from the skull. Leaving the lens in place during fixation preserves the tissue around the implant and the circular imprint that marks the imaged region. Brains were embedded horizontally in 4% agarose and cut into 100 µm horizontal sections on a vibratome, so that the sectioning plane orientation matches the imaging plane of the one-photon recording and the recorded neurons remain within a single section. Sections were kept in 1× PBS supplemented with 1:100 murine RNase inhibitor (M0314S, New England Biolabs) in 96-well plates until ex vivo structural imaging.

Following structural imaging, sections chosen for MERFISH were incubated in 70% ethanol at 4 °C for 16 h to permeabilize cell membranes, then washed twice in 30% formamide, 2× SSC at 47 °C for 30 min. Sections were transferred to an Eppendorf tube and were incubated in 50–70 µl encoding probe hybridization buffer at 37 °C for 48 h, ensuring the tissue was fully submerged. The hybridization buffer contained 1 nM of each encoding probe, 1 µM polyT-anchor probe (IDT), 0.1% w/v yeast tRNA (15401-011, Life Technologies), 10% v/v dextran sulfate (D8906, Sigma), 2× SSC and 1:100 murine RNase inhibitor. The polyT-anchor probe (/5Acryd/TTGAGTGGATGGAGTGTAATT + TT + TT + TT + TT + TT + TT + TT + TT + TT + T, where T+ is locked nucleic acid and /5Acryd/ is a 5′ acrydite modification) hybridizes to the polyA sequence of mRNAs and anchors them to the polyacrylamide gel in subsequent steps.

After encoding probe hybridization, sections were washed twice at 47 °C for 30 min, then incubated in pre-gel solution for 15 min at room temperature. The pre-gel solution consisted of 300 mM NaCl, 4% v/v 19:1 acrylamide/bisacrylamide, 60 mM Tris-HCl pH 8, and 0.2% v/v TEMED, supplemented with 1:100 murine RNase inhibitor. Each section was placed on a 1 mm silanized coverslip. Silanization of the coverslips were performed as described previously (Moffitt et al., 2016); 100 µl pre-gel solution supplemented with 1:1000 fiducial beads (Invitrogen, F8803) were applied and aspirated after a few seconds, three times in total. Coverslips were inverted onto 100 µl gel solution (pre-gel solution with 0.1% ammonium persulfate) on a Gel Slick-coated glass surface, a 50 g weight was placed on top, and left at room temperature for at least 1 h to polymerize. Samples were then transferred to Petri dishes containing 5 ml digestion buffer (2% w/v SDS, 0.5% v/v Triton X-100, 2× SSC) supplemented with 50 µl proteinase K (New England Biolabs (P8107S), 800 units/ml) incubated at 37 °C for 16 h. Cleared samples were washed twice in 2× SSC for 30 min at room temperature.

### Design and construction of encoding and readout probes for MERFISH

We used a 156-gene panel adapted with minor modifications from a previously published panel designed to characterize cell types in the MPOA (Moffitt et al., 2018). The final panel shared 153 genes with the published panel. Twenty genes that had previously been measured in sequential imaging rounds were incorporated into the combinatorial imaging rounds and processed and analyzed together with the remainder of the panel (Supplementary Table 1). Encoding probe construction and amplification were performed as previously described, except we did not excise the reverse transcription primer (Supplementary Table 2, Moffitt et al., 2018). MERFISH readout probes conjugated to Atto565 or Cy3B, Cy5 and Alexa488 were purchased from Biosynthesis or IDT. 20-bit barcodes were designed according to the Hamming-Distance-4, Hamming-Weight-4 encoding scheme as previously described (Supplementary Table 3, Chen et al., 2015). We included 60 blank barcodes to provide a measure of the false positive rate.

### Three-dimensional thick-tissue structural imaging

Sections (100 µm) were incubated in 1× PBS with 1:100 murine RNase inhibitor and Hoechst 33342 (1:100 v/v) for 30 min at room temperature. Up to three sections bearing the circular GRIN lens imprint were laid flat on clean, non-silanized coverslips, one per coverslip, and exposed to air for 1 min to improve adhesion and prevent movement during imaging. Imaging used a 3D thick-tissue MERFISH setup comprising a Nikon Ti-U body, an Olympus 60× NA 1.2 water-immersion objective (UPLSAPO60XW) and a spinning-disk confocal unit (Andor Dragonfly, ACC-CR-DFLY-202-40), as previously described (Fang et al., 2024). Illumination was provided by solid-state lasers at 647 nm (MBP Communications, 2RU-VFL-P-1500-647-B1R), 561 nm (MBP Communications, 2RU-VFL-P-1000-560-B1R), 488 nm (Coherent, Genesis MX488-1000 STM) and 405 nm (Coherent, Obis 405-200C).

Semi-dried samples were first imaged with a 10× air objective at 405 nm to generate a low-resolution overview of Hoechst-stained nuclei, and the region bearing the circular GRIN lens imprint was identified as the region of interest (Suppl. Fig. 4H). This region was then imaged at 405, 488 and 561 nm for nuclei, GCaMP and vessel stain respectively, using the 60× water-immersion objective at 1 µm step size. Afterwards, a drop of 70% ethanol was applied, the section lifted from the coverslip and transferred to 70% ethanol and processed for MERFISH as explained above. Structural imaging was repeated for all sections of interest.

### Three-dimensional thick-tissue MERFISH imaging

Samples were incubated for 30 min at room temperature with an Alexa488-conjugated probe targeting the polyA anchor probe to stain the mRNA pool and the first round of readout probes targeting the complementary regions of the encoding probes, in hybridization buffer for 20 min (2× SSC, 10% ethylene carbonate, 0.1% v/v Triton X-100, 1:100 RNase inhibitor). Readout and polyT probes were used at 1 nM and 6 nM final concentration, respectively. Unbound probes were washed away in 2× SSC with 10% ethylene carbonate for 20 min at room temperature. Samples were incubated in 2× SSC with Hoechst 33342 (Invitrogen, H3570) (1:100 v/v) for at least 15 min and mounted in the imaging chamber. Imaging buffer consisted of 2× SSC, 62.5 mM Tris pH 8, 10% w/v D-glucose, 2 mM Trolox (Sigma-Aldrich 238813), 0.5 mg/ml glucose oxidase (Sigma-Aldrich G2133) and 40 µg/ml catalase (Sigma-Aldrich C30), degassed for at least 30 min and supplemented with RNase inhibitor (1:100 v/v) before use. Samples were left for at least 15 min to allow the buffer to penetrate the tissue.

A 10× overview image at 405 nm was used to locate the GRIN lens imprint in each slice and to define a grid of field-of-view positions covering the region of interest. At each position we acquired, with the high-NA water objective, a single image of the fiducial beads at the coverslip surface for round-to-round drift correction, and z-stacks at 1 µm step size. In the first round, each field of view yielded a bead image plus z-stacks of total mRNA (488 nm), Hoechst-stained nuclei (405 nm) and MERFISH signal (561 and 647 nm); the mRNA stain and nuclear stacks were used for segmentation. Dyes were then cleaved by flowing 2 ml cleavage buffer (2× SSC, 50 mM TCEP; 646547, Sigma) with a 15 min incubation, followed by 2 ml wash buffer.

For each subsequent round, 3 ml of readout probes in hybridization buffer was flowed and allowed to hybridize for 20 min (3 min flow, 17 min pause). Two readout probes were hybridized per round, one Cy5-labeled and one Cy3B- or Atto565-labeled, at 5 nM each. Samples were washed with 2 ml wash buffer (2 min flow, 8 min pause) and 2 ml imaging buffer (2 min flow, 8 min pause). For every field of view in each round, we collected z-stacks at 1 µm step size in the 647 and 561 nm channels and a bead image in the 488 nm channel. Hybridization, washing, imaging, and cleavage were repeated for all rounds.

### MERFISH image analysis and cell segmentation

Image analysis used a customized Python based MERFISH analysis pipeline, MERlin, as previously described (Emanuel et al., 2020, Fang et al., 2024). Briefly, tiling artifacts at the 10% overlap between neighboring fields of view were corrected by stitching a subset of the DAPI channel with BigStitcher (Hörl et al., 2019) and applying the resulting transformation to every field of view. Image quality was enhanced with the content-aware restoration algorithm in the CSBDeep package (Weigert et al., 2018). Images from each round were aligned on the fiducial bead signal to remove stage drift relative to the first round. Images were high-pass filtered to remove background, deconvolved with 10 rounds of Lucy–Richardson deconvolution, and low-pass filtered to accommodate small shifts in apparent RNA centroid between rounds. Individual RNA molecules were identified with the pixel-based decoding algorithm in MERlin: adjacent pixels assigned the same barcode were aggregated into putative molecules as previously described (Moffitt et al., 2016, Emanuel et al., 2020). Cell boundaries were identified per field of view with Cellpose (Cellpose 2.0.5; Stringer et al. 2021) in 3D stitching mode, generating 2D masks from DAPI and polyT signal in each z plane and stitching consecutive masks into a 3D volume where they shared more than 40% area overlap.

### Registration between in vivo and structural images

After structural imaging, tiling artifacts were corrected using BigStitcher as described above, and fields of view were stitched into a high-resolution image of the imaged area in all three channels. Using the Control Point Selection tool in MATLAB R2023b, 20–40 pairs of corresponding landmarks were manually identified between the in vivo 561 nm image and a maximum-intensity projection of the ex vivo 561-nm image stack. To account for optical distortions introduced by GRIN lens between the in vivo image and the thick tissue section, 20-40 vascular landmarks visible in both images were manually selected as control-point pairs. A second-degree polynomial 2D transformation was estimated in MATLAB from these control points and applied to the in vivo image to align it with the ex vivo image. This global registration typically achieved alignment within a few micrometers. Regions showing residual misalignment greater than 10 µm, as determined by comparison of local vascular patterns, were subsequently cropped and refined independently by selecting new local control-point pairs and estimating a separate second-degree polynomial transformation for each region. Counterparts of the active cells identified in the one-photon recordings were then located in the ex vivo images using three criteria: the matching cell must carry a GCaMP signal; at least 10% of its DAPI stain signal must fall within the boundary determined from the one-photon recording with no more than one cell meeting this criterion within each boundary, and the match must be unique within 5 µm in depth. Cells with multiple equally good counterparts were discarded, as were cells whose one-photon footprints overlapped by more than 50%. Additional losses occurred due to distortions at the periphery of GRIN lens, potential loss of cells close to the cutting surface and weak expression of GCaMP.

### Registration between structural and MERFISH images

MERFISH and structural confocal images were registered manually using the circular damage mark left by the GRIN lens. Stitched images were divided into 200 µm × 200 µm tiles for single-cell registration. Active cells previously identified in the structural images were located manually and matched to cells in the MERFISH images using the nuclear stain pattern; the local neighborhood and cell shape provided sufficient cues for unique matching within each tile. The x, y and z coordinates and the segmentation identifiers were recorded for downstream analysis.

### Semi-automated cross-modal registration

As a parallel validation of the manual registration, we developed a semi-automated pipeline that carries cell identity through four image spaces: the one-photon field with CNMF-E masks, a confocal volume containing vasculature, GCaMP and DAPI channels, the MERFISH segmentation volume, and the MERFISH mosaic containing DAPI signal.

The one-photon field was first registered to the confocal frame using the shared vasculature, by control-point polynomial fitting or by automatic affine registration maximizing mutual information, with registration quality scored by tolerance-Dice overlap of vesselness-enhanced vasculature masks. Each one-photon mask was then assigned to the nearest GCaMP expressing cell recorded during structural imaging, the peak GCaMP intensity was used as a proxy for the cellular location.

Registering single cells across images from structural imaging and MERFISH imaging required a different approach, since the transform between them is only approximately affine and anisotropic, and no single global transform resolves individual correspondences globally. Therefore, we chose to utilize an approach where, first, we manually detect a common cell across the structural and MERFISH images using the DAPI stain channel. Common single cells are identified easily due to the high resolution in both images that preserves the cell shape as well as the local neighborhood. This common cell is then used as an anchor point, representing the only manual input required for the subsequent registration. Registration proceeds outward from this user-confirmed correspondence, with a local ridge-regularized affine transformation refitted at each step. Candidate cell pairs are scored using a weighted combination of z-weighted positional residual, log area ratio, and local size rank, with optimal pairings determined using the Hungarian algorithm. Matches are accepted only when confidence, margin over the next-best candidate, mutuality, and hard position and area criteria are satisfied. Registration is then extended through constellation matching, in which candidates are ranked according to the similarity of their nearest-neighbor offset patterns, providing a translation-invariant representation of the local cellular neighborhood. Each accepted cell pair is assigned a confidence score and classified into low-, medium-, or high-confidence tiers for downstream analyses.

Accuracy of the semi-automated registration was assessed against manually identified corresponding cells, independent of the anchor point, yielding Stage-4 accuracy in the low-to-mid 90% range among cells reached. The automated pipeline identified unique matches for 60 ± 14% of cells and reproduced the manual assignments for up to 64.2% of cells. End-to-end performance was additionally evaluated against an independently curated set of one-photon neurons matched to MERFISH features. Because localization errors accumulate to a few micrometers, whereas cellular features are packed more densely than this, exact top-1 identity recovery is inherently constrained by optical and segmentation resolution. Thus, location-tolerant accuracy, defined as the fraction of predictions falling within ∼20 µm of the curated location, was ∼90% or higher and provides a more appropriate measure of registration success.

Full parameters and the implementation, including a command-line interface and a desktop application for per-stage diagnostics and assisted anchor picking, are available at https://github.com/MIDAS-Repository/1P-MERFSH-Registration-Pipeline

### Clustering of MERFISH data and label transfer

We collected 238,845 cells from 7 animals and excluded cells smaller than 80 µm³ or larger than 3800 µm³. Gene counts were normalized by cell volume and scaled by 1000 to give a density per 1000 µm³ comparable across cells. We computed the median total molecular density across all cells and rescaled the volume-normalized matrix so that a typical cell reached a standardized density of 250 counts per 1000 µm³. Each gene count was then divided by the total count in that cell and scaled by 10,000 to get normalized expression values. The normalized expression values were log transformed and were subsequently combined across samples. Log transformed values were then standardized for each gene across all cells in the combined dataset by centering to zero mean and scaling to unit variance (z-scoring).

To assign molecular cell-class identities to the imaged cells, we performed anchor-based data integration using a Seurat v3–style canonical correlation analysis (CCA) framework (Stuart et al., 2019, Liu et al., 2021, Zhang et al., 2023) and a reference MERFISH dataset of cells from the MPOA (Moffitt et al., 2018). Volume-normalized counts from the reference dataset were preprocessed as described above. Data integration, label transfer, and all subsequent analyses involving the two datasets were restricted to genes shared between the reference and experimental MERFISH panels. *Fos* was excluded from the shared gene set because its expression changes following neuronal activation and is dependent on the interval between activity and tissue fixation. Because this interval differed between the reference and experimental procedures, differences in *Fos* expression could reflect experimental timing rather than molecular cell identity. We therefore excluded *Fos* to prevent this procedural difference from influencing label transfer and downstream comparisons. Each integration run began with the construction of a class-balanced reference. Specifically, for every annotated cell class in the reference dataset, we randomly selected up to 10,000 cells, thereby equalizing representation across classes and preventing high-abundance populations from disproportionately influencing the anchor-finding procedure.

Genes that were all-zero in either dataset were not included in the downstream analysis. Both datasets were subsequently log-transformed, z-scored, and subjected to principal component analysis (PCA), and the top 10 PCs were used as the shared low-dimensional space for neighborhood graph construction and CCA-based integration. Anchors between the reference and query datasets were identified using Seurat’s mutual nearest-neighbor framework, employing kNN search in PCA space and the default CCA-based weighting scheme. These anchors served as the basis for label transfer. For each MERFISH cell, class probabilities were computed from the 25 nearest anchor-linked reference cells using the standard Seurat label transfer model. To increase robustness with respect to stochastic variation in the class-balanced reference, we performed a bootstrap analysis, where the entire integration and label-transfer procedure was repeated three independent times. For each cell in our dataset, the predicted label and the associated confidence score were recorded for every run. The final assigned label for each cell was taken as the most frequently identified label and the highest confidence score with which that label was identified.

Neuronal cells were then assigned to finer clusters using the same label-transfer procedure with the following modifications, we subsampled the reference dataset to include up to 5000 cells per neuronal cluster and ran the integration and label transfer procedure 50 times. To restrict the analysis to populations characteristic of the imaged region, we compared each reference cluster’s mean abundance inside the region estimated to be overlapping with the imaged region in our samples with its abundance outside, retaining clusters preferentially represented within the projected imaging field. To this subset we added clusters with a median abundance of over 10 cells per slice that had previously shown preferential activation during parenting (Moffitt et al. 2018). This yielded 8 inhibitory clusters (I-7, I-10, I-11, I-12, I-14, I-15, I-16, I-34) and 5 excitatory clusters (E-7, E-8, E-12, E-15, E-17).

### Joint embedding of reference and MIDAS MERFISH datasets

To evaluate the correspondence between the reference and MIDAS datasets, cells from the two datasets were jointly embedded using genes measured in both MERFISH panels. The precomputed gene-wise z-scored expression values for the shared genes were used as input.

Principal-component analysis was performed on the combined expression matrix using the ARPACK singular-value decomposition solver, and 10 principal components were retained. Dataset-associated variation was corrected in principal-component space using Harmony (Korsunsky et al., 2019), with dataset identity specified as the integration covariate. A nearest-neighbor graph was constructed from the Harmony-corrected principal components using 30 nearest neighbors. A second joint embedding was generated after restricting both datasets to neuronal cells belonging to the 13 clusters identified previously for label transfer. The same integration procedure was applied using the shared genes, 10 principal components, Harmony correction by dataset, and 30 nearest neighbors. The integrated data were visualized using UMAP.

### Enrichment analysis for functionally annotated cells

Enrichment of transcriptomic clusters in functional ensembles was assessed by combining spatial transcriptomic profiles with functional annotations from calcium imaging. Each registered neuronal cell carried a neuronal cluster identity and a functional ensemble identity, with confidence scores for both.

Neuronal clusters with sufficient representation among functionally annotated cells were identified separately for each functional ensemble using Otsu thresholding. For each animal, the number of functionally annotated cells assigned to a given neuronal cluster and functional ensemble was normalized by the total number of functionally annotated neuronal cells recovered from that animal and multiplied by 100. These normalized values were summed across animals. Otsu’s method was applied to the positive values following log transformation to determine a data-driven threshold separating weakly and strongly represented clusters. The threshold was then transformed back to the original scale, and clusters at or above the threshold were retained for visualization and downstream interpretation. Although enrichment scores were initially calculated for all candidate neuronal clusters, only clusters passing the Otsu threshold were included in the reported results.

Enrichment was calculated independently within each animal by comparing the proportional representation of each neuronal cluster within a functional ensemble with its proportional representation in the local reference population where the reference population consisted of neuronal cells within the GRIN-lens implanted region:

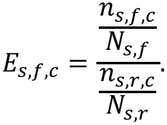

where *n_s,f,c_* is the number of cells from neuronal cluster c assigned to functional ensemble f in animal s, *N_s,f_* is the total number of cells assigned to that functional ensemble, *n_s,r,c_* is the number of cells from the same neuronal cluster in the GRIN-lens implanted region of animal s, and *N_s,r_* is the total number of neurons in the GRIN-lens implanted region of animal s. Only cells with a neuronal-cluster assignment confidence score greater than 0.7 were included in the cluster-specific counts. The total neuronal cell denominators were not filtered by neuronal-cluster assignment confidence. Per-animal enrichment ratios were summed across animals to obtain the reported enrichment score.

Expression values in the dot plots shown below the enrichment plots, as well as in Figure 5A, were calculated using all cells within each neuronal cluster rather than only the functionally annotated cells. This approach was used to obtain more robust estimates of cluster-level expression patterns, as the functionally annotated population comprises only a few hundred cells, whereas each neuronal cluster contains on the order of thousands of cells in the full dataset. Expression patterns calculated using only functionally annotated cells are provided in Supplementary Figure 5D.

### Ensemble-associated genes

Positive marker genes for each neuronal cluster were identified by Wilcoxon rank-sum testing against the remaining neuronal population using log1p-transformed normalized expression values, with Benjamini–Hochberg correction. Here we included all 155 of the 156 genes excluding *FOS;* this included *Arpp21, Avp, and Vip,* which were absent from the reference dataset (Moffitt et al.) but present in the current dataset. Cluster-versus-rest log2 fold changes were calculated from the corresponding normalized expression values. Genes with an adjusted *P<0.05*, log2 fold change ≥0.1, and expression in ≥5% of cells in the cluster were retained as positive markers. For each functional ensemble, the enrichment values of Otsu-selected neuronal clusters were normalized to sum to one. Gene scores were calculated for each gene and functional ensemble as follows,

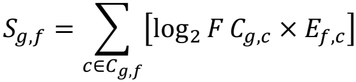

where the gene’s cluster-versus-rest log2 fold change (log_2_*FC_g.c_*) was multiplied by the corresponding normalized enrichment of each neuronal cluster (*E_f,c_*) in which the gene was identified as a positive marker, and these weighted values were summed across clusters.

For each gene, an ensemble-specific contrast was calculated by subtracting its mean score across the other three ensembles from its score in the ensemble of interest. Positive contrasts were retained as gene–ensemble associations and ranked by magnitude. Assignments were nonexclusive, allowing genes to be associated with multiple functional ensembles. The 15 highest-ranking genes for each ensemble were displayed.

### Predicted communication between ensembles

z-scored expression values were used to predict communication between molecular clusters and functional ensembles. All downstream analysis was conducted using communication-related genes measured in the MERFISH panel (Supplementary Table 4).

Genes were organized into signaling systems and classified as sender genes, comprising ligands and biosynthetic enzymes, or receiver genes, comprising receptors, ionotropic receptors, metabotropic receptors, and receptor-associated effectors (Supplementary Table 4). A signaling system was retained when at least one measured sender gene and at least one measured receiver gene were present in the MERFISH panel. Galanin signaling was resolved into Galanin–Galr1 and Galanin–Galr2 systems; the measured *Gal* ligand was included in both systems and evaluated separately with each receptor subtype.

For molecularly defined cluster *c* and signaling system *s* the sender score was calculated by setting negative cluster-level mean z-scored expression values to zero and then averaging across all measured sender genes assigned to that signaling system:

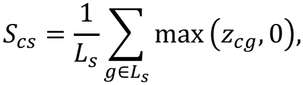

where *L_s_* is the set of measured sender genes associated with system *s*. The receiver score was calculated analogously:

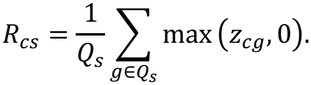

where *Q_s_* is the set of measured receiver genes associated with system *s*. Thus, when a signaling system contained multiple measured sender or receiver genes, their positive z-scored expression values were averaged.

Cluster-level sender and receiver scores were mapped onto the First Contact, Retrieval, Grooming, and Inhibited functional ensembles using the raw enrichment of each molecularly defined neuronal cluster in each ensemble. For functional ensemble *f* and signaling system *s*, the ensemble-level sender score was calculated by multiplying each cluster-level sender score by its corresponding enrichment value and summing across the clusters associated with that ensemble:

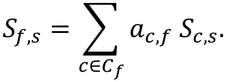

where *a_c_*_,*f*_ is the raw enrichment of molecularly defined neuronal cluster *c* in ensemble *f*, *C_f_* is the set of the clusters associated with that ensemble, and *S_c_*_,*s*_ is the sender score of cluster *c* for signaling system *s*. The ensemble-level receiver score was calculated analogously:

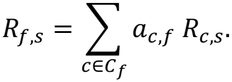

where *R_c_*_,*s*_ is the receiver score of cluster *c* for signaling system *s*. These enrichment-weighted sums incorporated both the sender or receiver expression score of each neuronal cluster and the magnitude of its enrichment above background in the corresponding functional ensemble.

For signaling system *s* and an ordered pair consisting of sender ensemble *f_i_* and receiver ensemble *f*_j_, the expression-based communication score was calculated as:

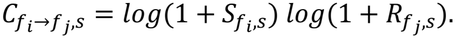

This calculation produced a directed expression-based score for every sender-ensemble, receiver-ensemble, and signaling-system combination.

Spatial proximity was incorporated using the three-dimensional MERFISH coordinates of individual cells.

Neuronal cells were labeled by their molecularly defined neuronal cluster identity, whereas non-neuronal cells were labeled by cell class. A k-dimensional tree was used to identify all cells within radius *r* of each index cell, with the index cell excluded from its own neighborhood. For index cell *i*, the local proportion of neighborhood label *ℓ* was

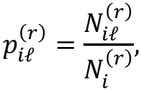

where 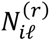 is the number of neighboring cells carrying label *ℓ* and 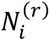 is the total number of neighboring cells within radius *r*. Cells without neighbors at a given radius were assigned a zero-valued neighborhood profile. The cluster-level neighborhood composition was obtained by averaging these cell-level proportions across all index cells belonging to the cluster *c*:

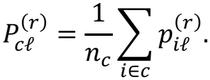

A radius of 150 µm was used for Galanin–Galr1, Galanin–Galr2, CCK, CRH/Urocortin, Neurotensin, and Tachykinin signaling. A radius of 100 µm was used for the remaining retained systems.

For a sender ensemble *f_i_* and signaling system *s*, the ensemble-level neighborhood profile was obtained by combining the cluster-level profiles at the system-specific radius *r_s_* using the enrichment weights:

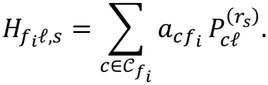

The spatial proximity weight for receiver ensemble *f*_j_ was then calculated by combining the abundances of its constituent molecular clusters in the sender ensemble neighborhood:

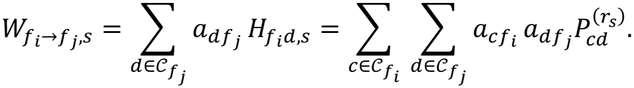

The final spatially weighted communication score was calculated as

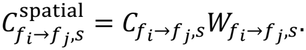

Scores were summed across signaling systems or presented separately to construct the directed 4 × 4 communication matrix connecting the four functional ensembles:

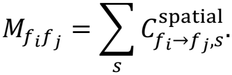

Rows of the matrix corresponded to sender ensembles and columns corresponded to receiver ensembles. For valence-resolved summaries, signaling systems were annotated according to their dominant receptor coupling, for Gi-associated inhibitory systems and Gq/Gs-associated excitatory systems.

To identify the neuronal cluster pairs contributing to an ensemble-level interaction, each ensemble- and system-specific score was decomposed using the same cluster sender scores, cluster receiver scores, enrichment weights, and system-specific spatial neighborhood profile used above. For sender cluster *c*, receiver cluster *d*, and signaling system *s*, the unscaled cluster-pair weight was

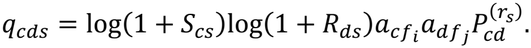

Within each signaling system, these cluster-pair weights were rescaled so that their sum equaled the corresponding ensemble-level spatial communication score:

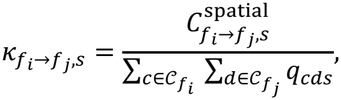

The allocated contribution of sender cluster *c* and receiver cluster *d* to communication between *f_i_* and *f*_j_ through system *s* was then

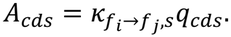

Allocated cluster-pair contributions were summed across signaling systems to identify the neuronal-cluster pairs contributing most strongly to communication from each parenting-related ensemble to the Inhibited ensemble.

### Quantification and statistical analysis

Calcium imaging data were analyzed in MATLAB R**2023b**; MERFISH data were analyzed in Python and R. Analyses used custom scripts except where a published package is named. Statistical tests, corrections for multiple comparisons, permutation counts and the definition of *n* are given in the section describing each analysis.

Sessions were treated as independent observations, since recordings were made in naturalistic home-cage conditions without training, behavior in one session does not depend on preceding sessions, and fields of view differ across sessions such that largely non-overlapping populations of neurons are sampled.

## Data and code availability

All data that support the findings of this study are either present in figures and extended data, or available from the Dulac lab GitHub (https://github.com/Dulac-Lab) and Zhuang lab Github (https://github.com/ZhuangLab) databases or from the corresponding author upon request.

---

**Figure S1.**
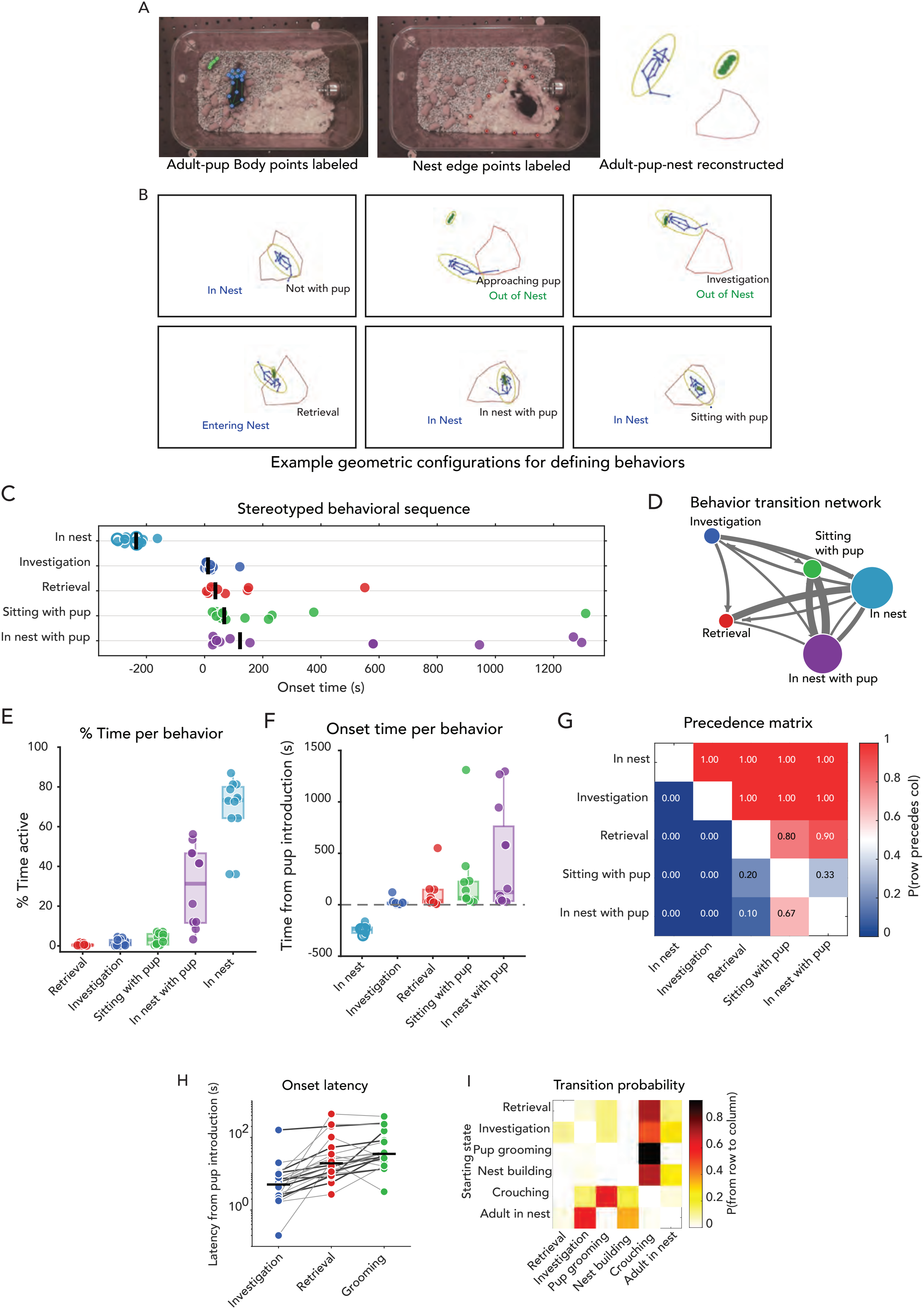
Pose tracking and automated behavior scoring. **(A)** Markerless pose tracking. Left, 14 body points on the adult and 4 on the pup; middle, 10 edge points delineating the nest; right, the reconstructed adult (blue), pup (green) and nest (red) used to compute geometric relationships. Ellipses define interaction zones around the adult and pup. **(B)** Example geometric configurations used to define behaviors. Each panel shows the reconstructed adult, pup and nest for one labeled configuration. **(C–G)** Behavior scored by the automated pipeline in 12 first-parenting sessions from a separate cohort of mothers, which includes animals whose lens placement missed the target. (C) Time of first occurrence of each behavior, one point per session; black bar, median. (D) Behavior transition network, plotted as in Figure 1H. (E) Percentage of session time in each behavior. (F) Time of first occurrence relative to pup introduction. (G) Pairwise precedence matrix, plotted as in Figure 1F. Kendall’s *W* = 0.911, p = 0.001. **(H)** Latency from pup introduction to the first investigation, retrieval and grooming bout in the manually scored sessions. Lines connect measurements from the same session; black bars, median. Logarithmic scale. **(I)** Transition probability matrix for the manually scored behaviors. Each entry is the probability of entering the column behavior given the row behavior.

**Figure S2.**
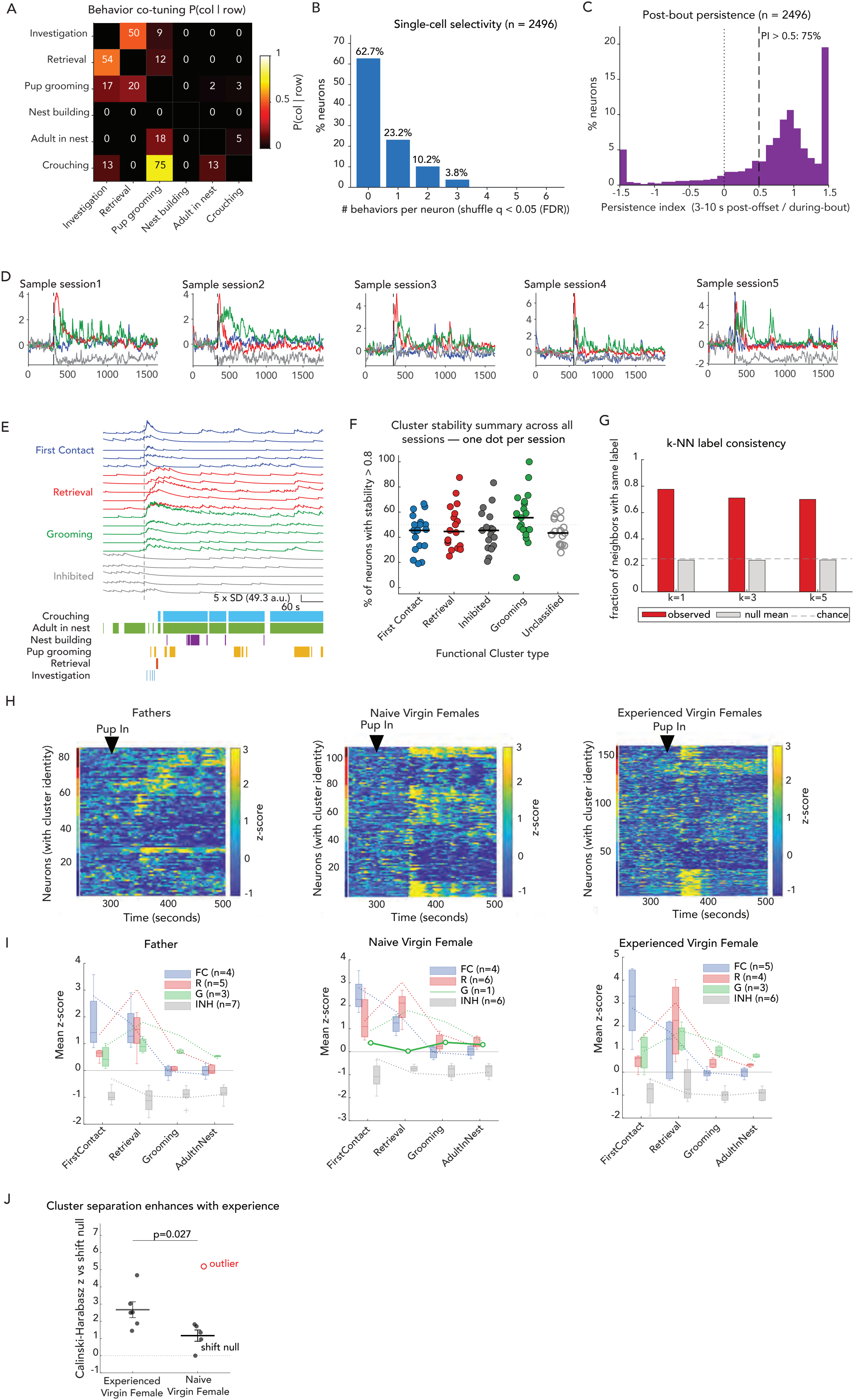
Tuning overlap, selectivity, persistence, single-neuron examples and ensemble reproducibility. **(A)** Behavior co-tuning. Each entry is the percentage of neurons tuned to the row behavior that are also tuned to the column behavior. The matrix is directional because the tuned populations differ in size. **(B)** Distribution of the number of behaviors to which each neuron is tuned (shuffle q < 0.05, FDR; n = 2,496 neurons). **(C)** Distribution of the post-bout persistence index, the ratio of mean activity in the 3–10 s after bout offset to mean activity during the bout (n = 2,496 neurons). Dashed line, PI = 0.5, exceeded by 75% of neurons. Values are clipped at |PI| = 1.5. **(D)** Mean activity of each functional ensemble in five representative sessions, colored as in Figure 2C. Dashed line, pup introduction. The same four response types recur across sessions and animals. **(E)** Example single neurons from one session. For each ensemble, the five example neurons are shown, colored by ensemble; traces are z-scored and offset vertically. Dashed line, pup introduction. Scale bars as indicated. Below, bouts of each scored behavior over the same interval; bouts shorter than the width of a plotted line are drawn at a minimum width so that brief actions remain visible. **(F)** k-nearest-neighbor consistency of cluster identity: the fraction of each neuron’s k nearest neighbors in behavior-profile space sharing its ensemble label, for k = 1, 3 and 5. Red, observed; gray, null mean from permuted labels; dashed line, chance. **(G)** Percentage of neurons per session whose ensemble assignment was stable above 0.8 across bootstrap resampling, shown separately for each functional ensemble and for neurons not assigned to any ensemble (Unlabeled). Each point is one session; black bar, median. **(H)** Activity of all recorded neurons from a representative father (left), naive virgin female (middle) and an experienced virgin female (right), aligned to pup introduction (arrowhead). Neurons are sorted by ensemble identity, indicated by the color bar at left. Representative sessions of 86, 109 and 160 neurons respectively. **(I)** Behavior-response profiles of the four ensembles in fathers (left), naive virgin females (middle) and experienced virgin females (right). Boxes show the median and interquartile range across sessions, whiskers the range within 1.5 IQR; dotted lines are the corresponding mother behavior profile. n in each legend is the number of sessions in which that ensemble was confidently identified. **(J)** Cluster separability in experienced compared with naive virgin females. Calinski-Harabasz index of the ensemble partition, z-scored against a circular-shift null; zero indicates no separation beyond chance. Each point is one session (n = 6 and 6); mean and error bars, S.E.M. Open red circle, one session excluded as an outlier (Grubbs test, α = 0.10). Two-sided Welch t-test.

**Figure S3.**
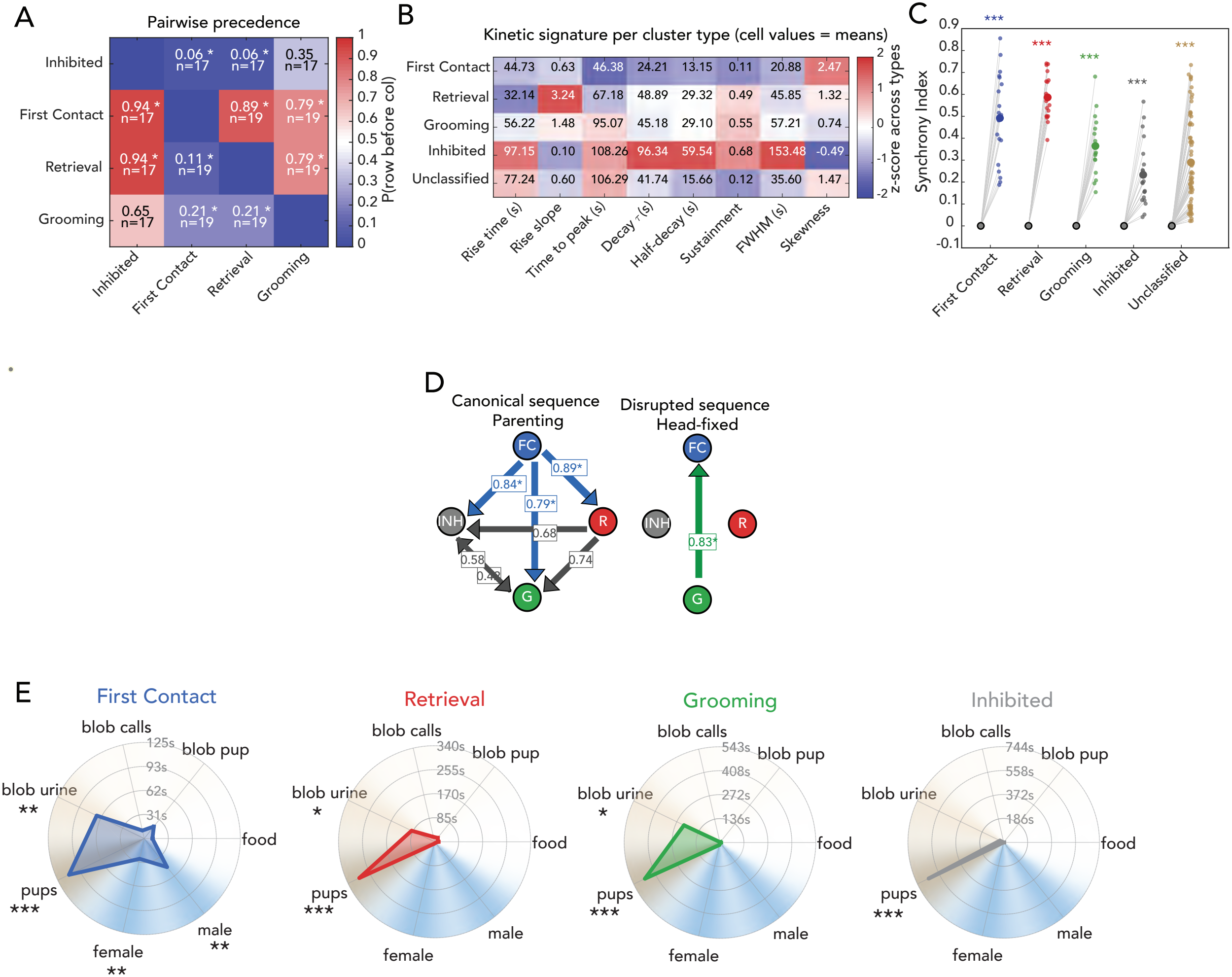
Ensemble precedence, kinetics, effective circuit and stimulus tuning. **(A)** Pairwise precedence between ensembles. Each entry is the proportion of sessions in which the row ensemble activated before the column ensemble; n indicates the number of sessions contributing to each comparison. *mark proportions significantly different from chance (two-sided binomial test: p < 0.05). **(B)** Synchrony index for every activation of each ensemble, plotted against its circular-shift null (open circles). One-sided permutation test against 500 circular shuffles (Methods). ***p < 0.001. **(C)** Kinetic signature of each ensemble. Cell values are means across cluster instances; color is the z-score of each measure across ensemble types. **(D)** Cluster-level effective circuit in the unrestricted (left) and motor-restricted (right) conditions. Edge weights are directed interaction strengths between ensembles; asterisks mark significant edges. Under motor restriction the forward edges from First Contact collapse and the Inhibited ensemble is disconnected. **(E)** Stimulus panel. Each session comprised a baseline period, a test stimulus and a reference pup presentation. Pup-derived cues: a silicone blob, blob with pup calls, blob with pup urine. Social cues: adult female and adult male. Food served as a non-social control. **(F)** Percentage of trials in which the stimulus was retrieved to the nest. Only the pup and the blob carrying pup urine exceeded chance (dashed line). Sample sizes in parentheses. Asterisks mark proportions significantly different from the blob control (z-test of proportions): *p < 0.05. **(G)** Tuning of each ensemble across stimuli, plotted as activation duration on a polar axis. First Contact responds to pups, pup urine and both adult conspecifics; the three downstream ensembles are progressively more pup-specific. Asterisks mark activation duration significantly greater than to the blob control (two-sample t-test): *p < 0.05, \*\***p < 0.01,** ***p < 0.001.

**Figure S4.**
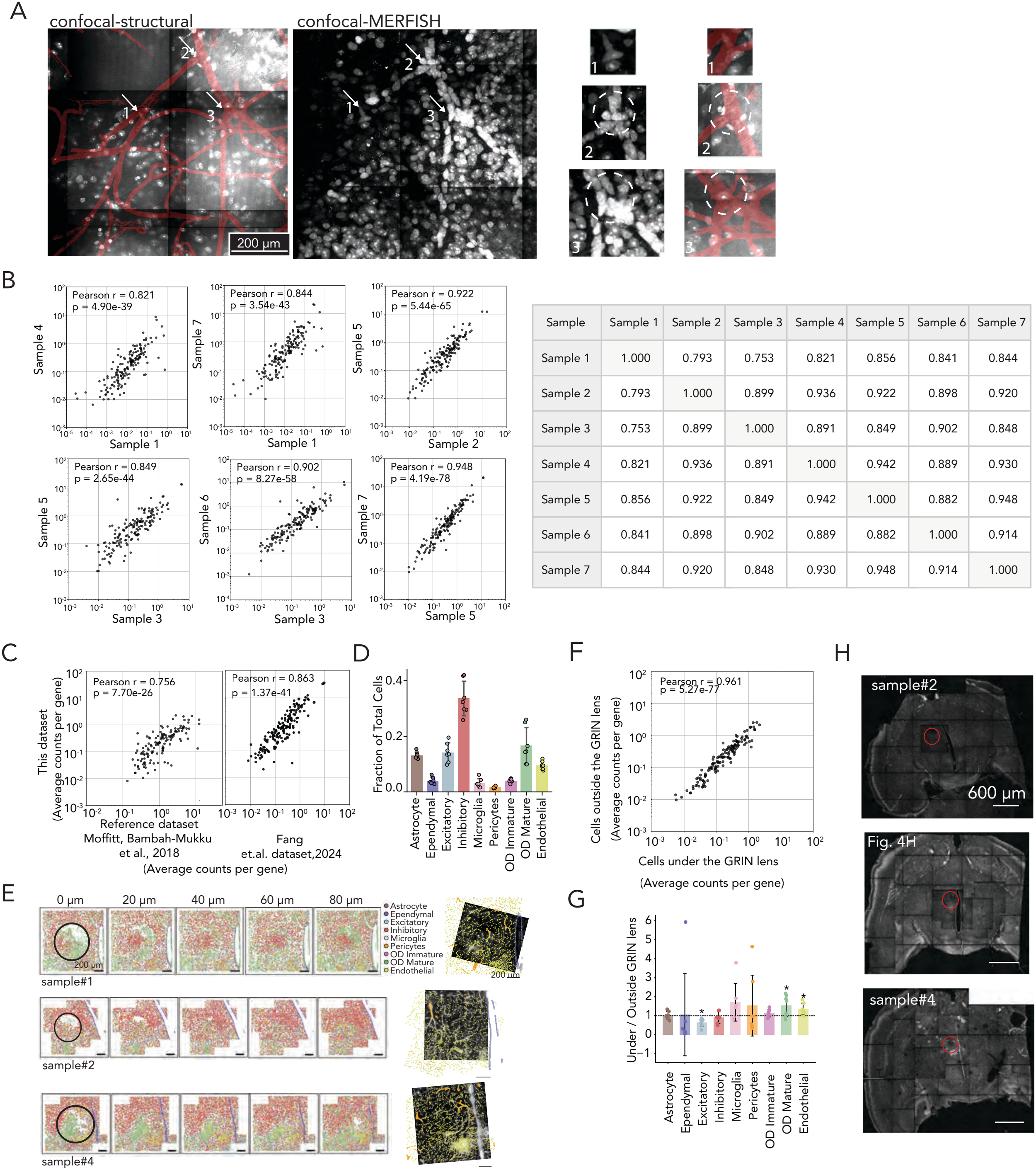
MERFISH quality control and effect of the GRIN lens implant. **(A**) Pairwise comparisons of mean gene expression across all 21 pairs of the seven MERFISH replicates, a subset of them are shown as scatter plots. Pearson’s correlation coefficient (*r*) and corresponding *P* values are indicated. Pearson correlation coefficients for all pairwise sample comparisons are shown in the table on the right.**(B)** Comparison of mean gene expression in the combined MIDAS dataset across all samples with published measurements from the same region. Comparisons are shown with the Moffitt et al. 2018 reference dataset (left) and Fang et al. 2024 3D MERFISH dataset (right). **(C)** Fraction of total cells assigned to each cell class. Each point represents one replicate; bars indicate the mean, and error bars indicate the standard deviation (SD). **(D)** Spatial distribution of annotated cell classes across three representative samples, shown in five consecutive 20-µm-thick intervals along the *z* axis. Each image displays the cells within one 20-µm-thick slab, together spanning the full 100-µm section. The circle marks the imprint of the GRIN lens. For each sample, the rightmost image shows the overlay of endothelial, pericyte, and ependymal cell distributions with the corresponding vascular pattern measured during confocal structural imaging, as in Fig. 4H. Scale bar, 200 µm. **(E)** Scatter plot comparing mean gene expression in cells beneath the GRIN lens with that in cells outside the imaged region. Pearson’s correlation coefficient (*r*) and corresponding *P* value are indicated. **(F)** Ratio of cell abundance beneath the GRIN lens to that outside the lens for each cell class. Each point represents one replicate; bars indicate the mean, and error bars indicate the SD. The dashed line indicates a ratio of 1. **(G)** Whole-tissue sections from all samples imaged at low magnification using a 10× objective with nuclear staining. Black circles indicate the GRIN lens implant scar. After locating the tissue region with a vascular pattern corresponding to the in vivo one-photon image, a 600 × 600 × 100 µm volume centered on the GRIN lens location was imaged at higher resolution during structural imaging and subsequently analyzed by MERFISH.

**Figure S5.**
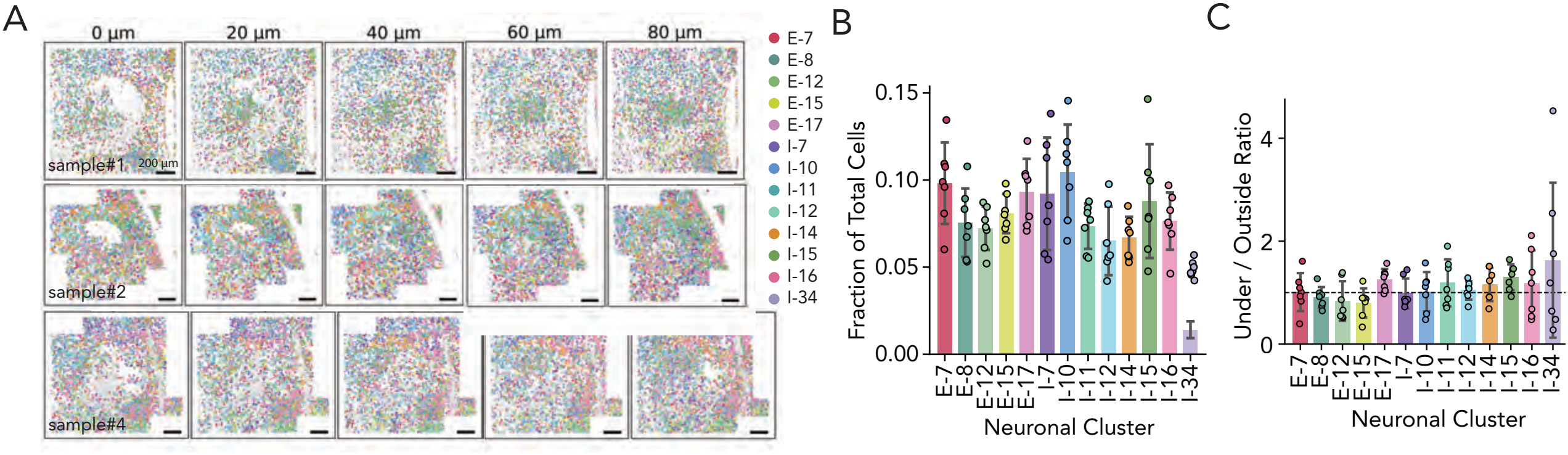
Neuronal cluster distribution across samples. **(A)** Spatial distribution of neuronal clusters in a subset of samples shown in Supp. Fig. 4D, shown in consecutive 10-µm-thick intervals along the *z*-axis. Each image displays the cells within one 10-µm-thick slab, together spanning the full 100-µm section. The circle marks the imprint of the GRIN lens. Scale bar, 200 µm. **(B)** Fraction of total cells assigned to each neuronal cluster across the seven samples. Each point represents one replicate; bars indicate the mean, and error bars indicate the standard deviation (SD). **(C)** Ratio of cell abundance beneath the GRIN lens to that outside the lens for each neuronal cluster across the seven samples. Each point represents one replicate; bars indicate the mean, and error bars indicate the SD. The dashed line indicates a ratio of 1.

**Figure S6.**
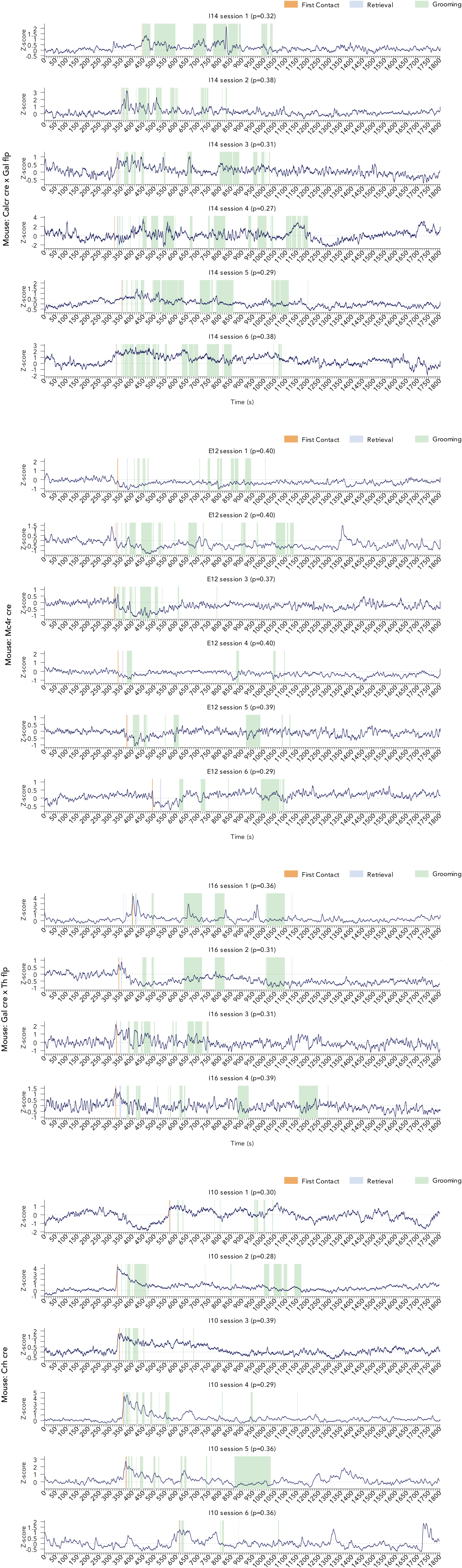
Individual sessions from the targeted recordings. Mean activity of the classified cluster in every recorded session, grouped by the molecularly defined population recorded (I-14, Gal/Calcr; E12, Mc4r; I16, Gal/Th; I-10, Crh). Each panel title gives the molecular cluster, the session number and the classifier’s confidence for that session’s assignment (p, the posterior probability of the winning class; chance = 0.25). Colored bands mark behavior bouts: first contact (orange), retrieval (blue), grooming (green). Dotted line, baseline.

**Figure S7.**
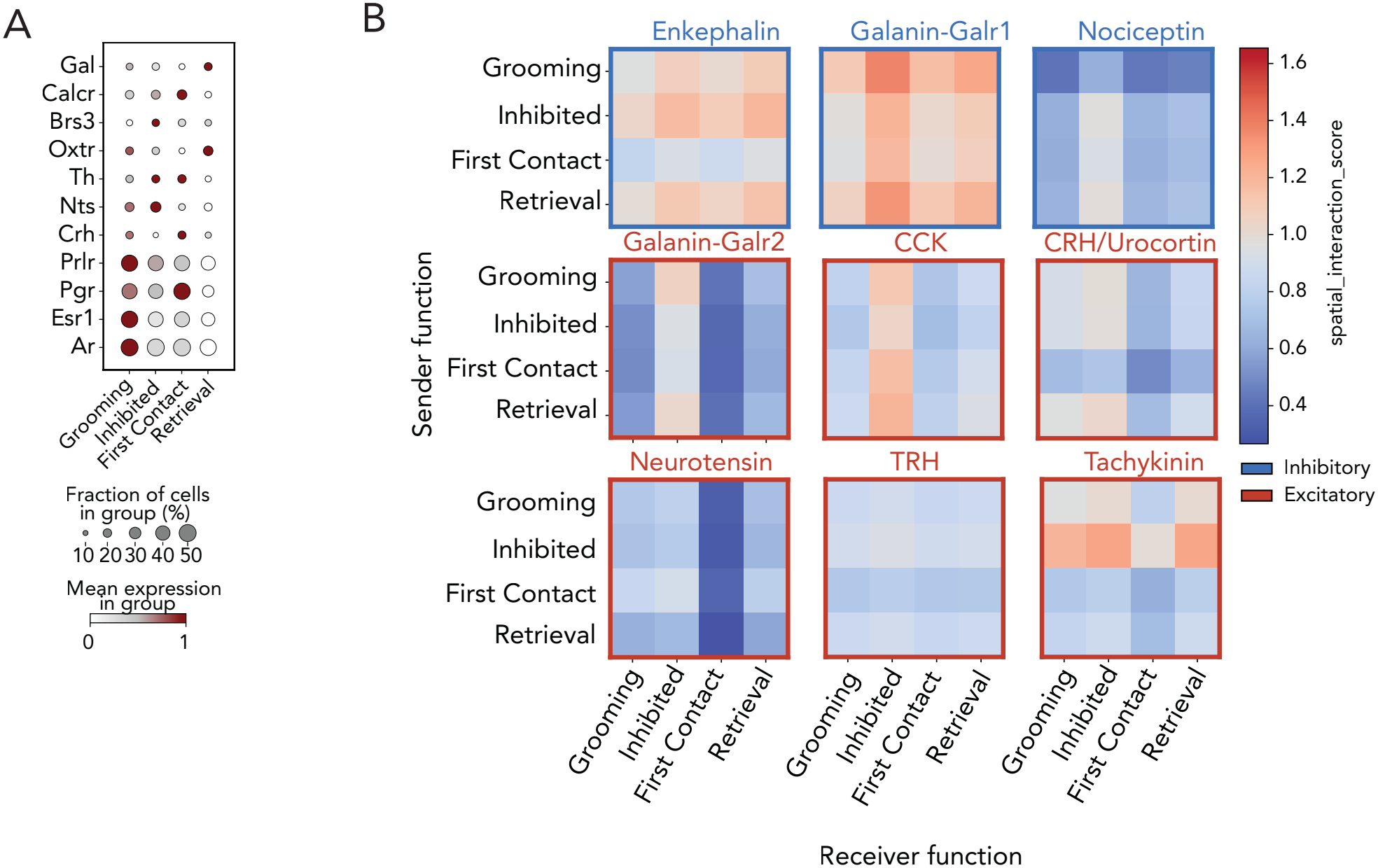
Ensemble marker expression and signaling-system-resolved communication. (A) Marker-gene expression in functionally annotated cells from each functional ensemble. Dot size indicates the fraction of cells in each ensemble expressing the corresponding gene, and color indicates the gene’s mean expression. (B) Predicted communication scores between functional ensembles, shown separately for each signaling system. Each heatmap represents one signaling system; rows indicate the sending ensemble, columns the receiving ensemble. Panel borders indicate the predominant signaling valence, with blue denoting inhibitory and red denoting excitatory systems.

